# Learning to generalize a categorization rule through alignment of decision-making landscapes

**DOI:** 10.64898/2026.12.16.774722

**Authors:** Tianlin Luo, Jiahao Wu, Gouki Okazawa

## Abstract

Generalizing a learned categorization rule to novel stimuli requires extracting category-defining features and routing them to appropriate behavioral responses. Although invariant category representations in sensory cortex are considered a key substrate for such generalization, whether and how downstream decision-making circuits contribute remains poorly understood. Here we show that, as macaque monkeys learn to generalize an object categorization rule, the ventrolateral prefrontal cortex (PFC) exhibits converging decision-making dynamics, in which multi-dimensional sensory inputs are progressively aligned so that they flow along nearby dynamical landscapes across category exemplars. Monkeys were trained to perform a human-versus-monkey categorization task using a single set of face identities, and then tested on novel identity sets. They initially generalized poorly but learned to generalize well as they experienced more novel face sets. Strikingly, even before generalization learning occurred, PFC activity encoded category information about novel sets as strongly as about the trained sets; instead, what changed with learning was the alignment and proximity of neural geometry across face sets. Concomitantly, decision-making dynamics for novel stimuli were shaped to more effectively transform category signals into choice encoding. Network modeling revealed that reproducing these PFC dynamics requires aligning multi-dimensional sensory inputs, rather than merely adjusting the readout of task-relevant sensory signals. Together, these results suggest that category generalization proceeds through the alignment of signals across exemplars, allowing novel stimuli to draw on geometrically proximal computational resources in neural state space.

## Introduction

To interact successfully with objects in the outside world, the brain must learn to classify stimuli based on various rules and generalize those rules to novel stimuli. Novel stimuli can differ from training exemplars along many sensory dimensions, and only some dimensions can be relevant to the correct classification. Successful generalization therefore requires identifying appropriate features from high-dimensional inputs (Battleday et al. 2020; Sorscher et al. 2022; Wakhloo et al. 2026) and routing only these task-relevant features to appropriate behavioral outputs (Miller and Cohen 2001). Furthermore, this capacity for generalization should be acquired incrementally; as the brain encounters more exemplars, it progressively improves generalization to novel stimuli (Sorscher et al. 2022; Wakhloo et al. 2026).

What are the neural substrates of such progressive generalization? One candidate mechanism involves categorical representations in sensory systems and their readout by downstream circuits that could be shaped through perceptual or category learning (De Baene et al. 2008; Pearl et al. 2024; Sigala and Logothetis 2002; Wang et al. 2025). A key computation of the ventral visual pathway is considered to form invariant object representations in which neural populations encode object categories regardless of changes in nuisance parameters such as location and size (Kar and DiCarlo 2024). This invariant encoding allows downstream circuits to simply adjust readout of sensory cortical activity to extract features diagnostic for categorization (Law and Gold 2009; Majaj et al. 2015). Such filtering of sensory inputs leads to selective coding of task-relevant sensory information in decision-related areas in frontoparietal networks after category learning (Freedman and Assad 2016; Freedman et al. 2001; Law and Gold 2008; Mack et al. 2020; Pan and Sakagami 2012). Consistent with this view, a simple linear weighted sum of population neural responses in the ventral pathway is enough for invariant decoding of object categories (Majaj et al. 2015).

However, work on the prefrontal cortex (PFC) raises yet another possibility: the internal dynamics in decision-making circuitry may also subserve category generalization. PFC neurons often encode both task-relevant and -irrelevant variables, exhibiting high-dimensional mixed selectivity (Lauwereyns et al. 2001; Rigotti et al. 2013) even outside active behavioral tasks (Mergan et al. 2025; Rose and Ponce 2024; Sharma et al. 2024). Thus, task-relevant information is not necessarily filtered before reaching the PFC but can be selected to guide behavior through the PFC’s internal dynamics (Aoi et al. 2020; Mante et al. 2013). In particular, a growing body of work shows that the generalization of task rules can be achieved through forming disentangled, structured representations of task variables shared across tasks (Bernardi et al. 2020; Courellis et al. 2024; Ostojic and Fusi 2024; Tafazoli et al. 2026; Xue and Okazawa 2026). Theoretical work also reveals that network models form common decision-making dynamics when learning similar tasks (Goudar et al. 2023). Yet, it has not been empirically shown whether and how these representations and dynamics in decision-making circuits evolve during category learning.

Here, we show that PFC population activity reflects the learning of category generalization through progressively aligning the decision-making dynamics across different exemplars onto proximal neural subspaces. We trained macaque monkeys to categorize a morph continuum between pairs of human and monkey faces. Training used only a single set of facial identities, whereas generalization was tested with novel identity sets. Monkeys initially performed poorly on novel face sets, but they began to generalize the rule more quickly as they learned more sets. We found the neural dynamics spanned distinct subspaces for the learned and novel stimuli, but they gradually aligned as the monkeys learned new sets. Modeling revealed that such a generalization mechanism in the decision-making circuit arises when networks receive and align multi-dimensional sensory inputs rather than receiving only task-relevant signals. Together, our results demonstrate that the learning process of category generalization clearly manifests as the alignment of dynamical landscapes in neural populations representing decision formation.

## Results

### Monkeys gradually generalize face categorization rules over different exemplars

We developed a face categorization task with multiple stimulus sets to study how monkeys learn a categorization rule across novel stimuli (Fig. 1A–D). In each trial, after monkeys fixated on a central fixation point, they viewed an image drawn from a morph continuum between a human face and a monkey face. They were required to judge its category (human versus monkey) and, after a delay, report their decision by making a saccade to one of two target dots (Fig. 1A). Stimulus difficulty was controlled by varying the morph level (stimulus strength). Within a trial, the morph level of a face stimulus fluctuates rapidly (106.7 ms cycle; Fig. 1A inset) around the trial’s mean level, providing noisy sensory evidence. We created four stimulus sets from four pairs of human and monkey face identities drawn from a parametric face space (Fig. 1B; see Methods). Monkeys were first trained on set 1 until their categorization performance plateaued, at which point set 2 was introduced (Fig. 1C). Once performance on set 2 plateaued, set 3 was introduced and trained, followed by set 4. A new set and set 1 were interleaved within each session, alternating every *∼*100 trials without an explicit cue during recording (Fig. 1D). This design allowed us to track the full progression of learning to generalize a categorization rule, while directly comparing neural activity between the trained (set 1) and each novel set.

**Figure 1:**
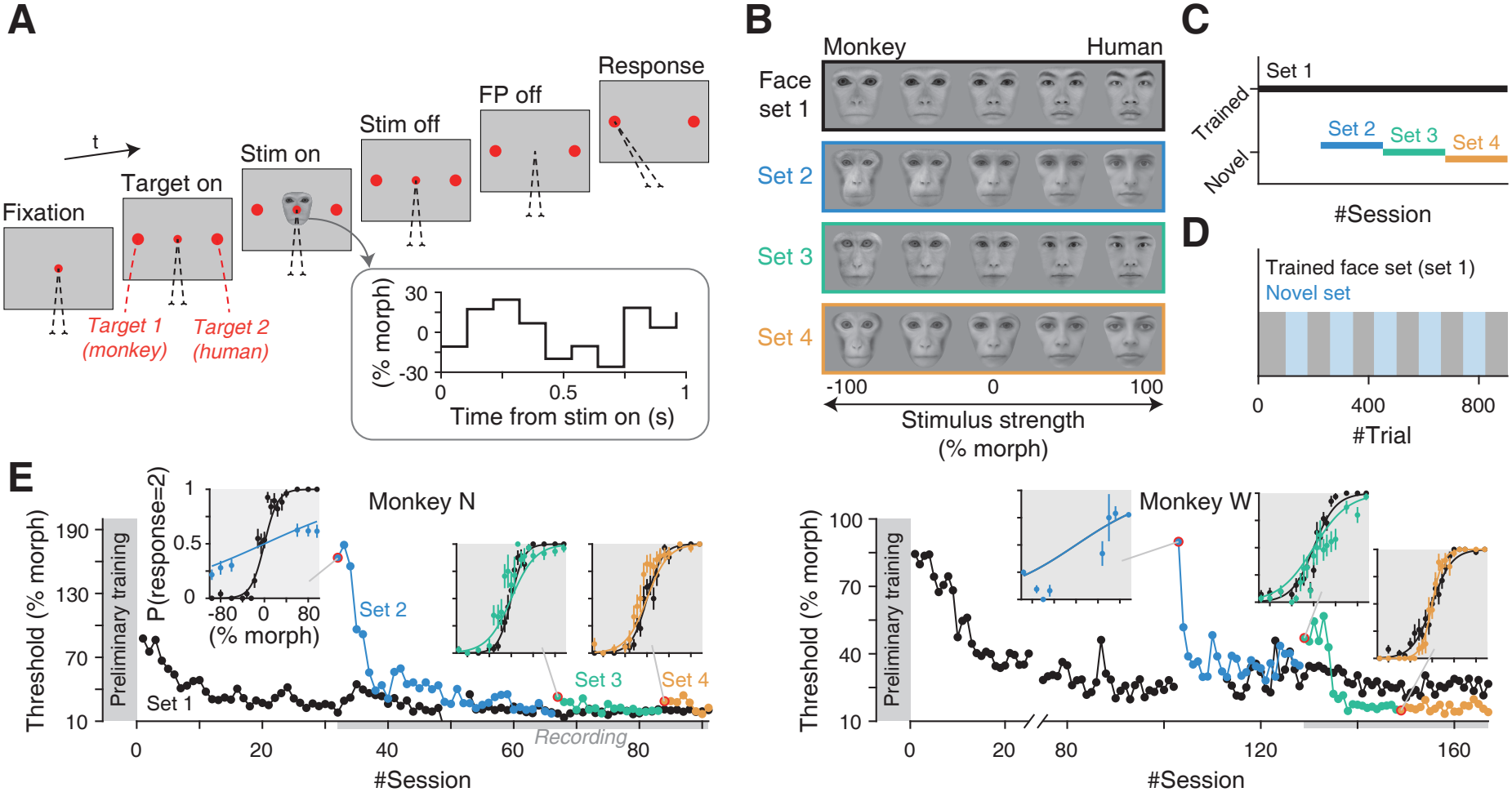
Monkeys progressively learned to generalize a face categorization rule across multiple stimulus sets. (**A**) On each trial, after fixation, two targets appeared, followed by a face stimulus randomly drawn from a morph continuum between human and monkey faces (variable stimulus duration: 213–1,067 ms) presented foveally. During stimulus presentation, the morph level of a face stimulus fluctuates rapidly around the trial’s mean level (106.7 ms cycle; inset), providing noisy sensory evidence. After a delay and fixation offset, the monkey reported the face category (human vs. monkey) by making a saccade to one of the two targets. (**B**) We used four stimulus sets, each generated by morphing different monkey and human face identities (see Methods). Human faces were based on images obtained from the Tsinghua Facial Expression database (Yang et al. 2020), Radboud database (Langner et al. 2010), and FEI database (https://fei.edu.br/cet/facedatabase.html) and used with permission. (**C**) Session design. After monkeys fully learned face set 1, a novel set (set 2) was introduced and trained until the performance plateaued. This procedure was repeated sequentially for sets 3 and 4. (**D**) Within each session, we interleaved set 1 and novel set (set 2 for monkey N, 3 and 4 for both monkeys) in ∼100-trial blocks, enabling direct comparison of neural responses to the trained and novel sets. (E) Generalization performance improved progressively; monkeys generalized poorly to set 2, substantially better to set 3, and almost fully to set 4. Data are shown after the session in which monkeys learned the stimulus-target associations for set 1 (threshold < 100% morph). In Monkey W, set 2 training occurred without interleaving set 1 because neural recording started from set 3. Insets display psychometric functions from the first session of each novel face set. Error bars in insets indicate S.E.M. across trials.

Two monkeys progressively developed the ability to generalize a categorization rule to novel stimulus sets (Fig. 1E). Once discrimination thresholds (the stimulus strength corresponding to 81.6% correct) for set 1 plateaued at *∼*20% morph level, we introduced set 2 and found that the monkeys generalized the rule poorly in the first session (Fig. 1E left insets). After more than 10 days of training on set 2, performance stabilized at a level comparable to set 1. When set 3 was subsequently introduced, generalization was markedly better; the monkeys made virtually no errors on the prototypes, though discrimination thresholds were poorer than those of set 1 (Fig. 1E middle insets; *p <* 4.5 *×* 10*^−^*^4^ for both monkeys, Wald *z*-test). Upon introduction of set 4, monkeys now performed well from the first session, indicating good generalization (Fig. 1E right insets). After these four sets, monkeys successfully classified arbitrary novel faces (Supplementary Fig. 1).

### Dissociable choice and exemplar encoding in prefrontal cortex

To investigate the neural basis of category generalization during decision making, we performed chronic population recordings from the ventrolateral prefrontal cortex (vlPFC) using a 96-channel

Utah array during generalization sessions. The vlPFC has strong interaction with the IT cortex (Kar and DiCarlo 2021) and exhibits rich decision-related dynamics (Kadohisa et al. 2023; Passingham and Wise 2012), making it well-positioned to test whether the process of category generalization can be traced in regions downstream of visual areas. In each daily session, we isolated *∼*200 single and multi units, providing sufficient population samples to characterize neural dynamics as the monkeys progressed through learning.

We first characterized basic PFC response properties using sessions in which monkeys had already learned two sets (sets 1 and 2). Individual neurons exhibited rich activity dynamics and selectivity for multiple task variables. Example units showed diverging activity for monkey versus human faces during stimulus presentation, as well as activity separating the animal’s upcoming choice around the time of behavioral response (Fig. 2A; Supplementary Fig. 2A). Notably, there were also units showing distinct activity for sets 1 and 2 (Fig. 2A, bottom two) even though the monkey could categorize both sets equally well under the same rule. To estimate the proportion of units selective for different task variables, we performed a three-way analysis of variance (ANOVA) on neural activity averaged across 200–400 ms after stimulus onset. The proportions of units exhibiting significant main effects of category, choice, and face set were 30% (20%), 63% (18%), and 20% (17%) for monkey W (monkey N), with a substantial fraction of units showing overlapping selectivity across multiple task variables. (Fig. 2B).

**Figure 2:**
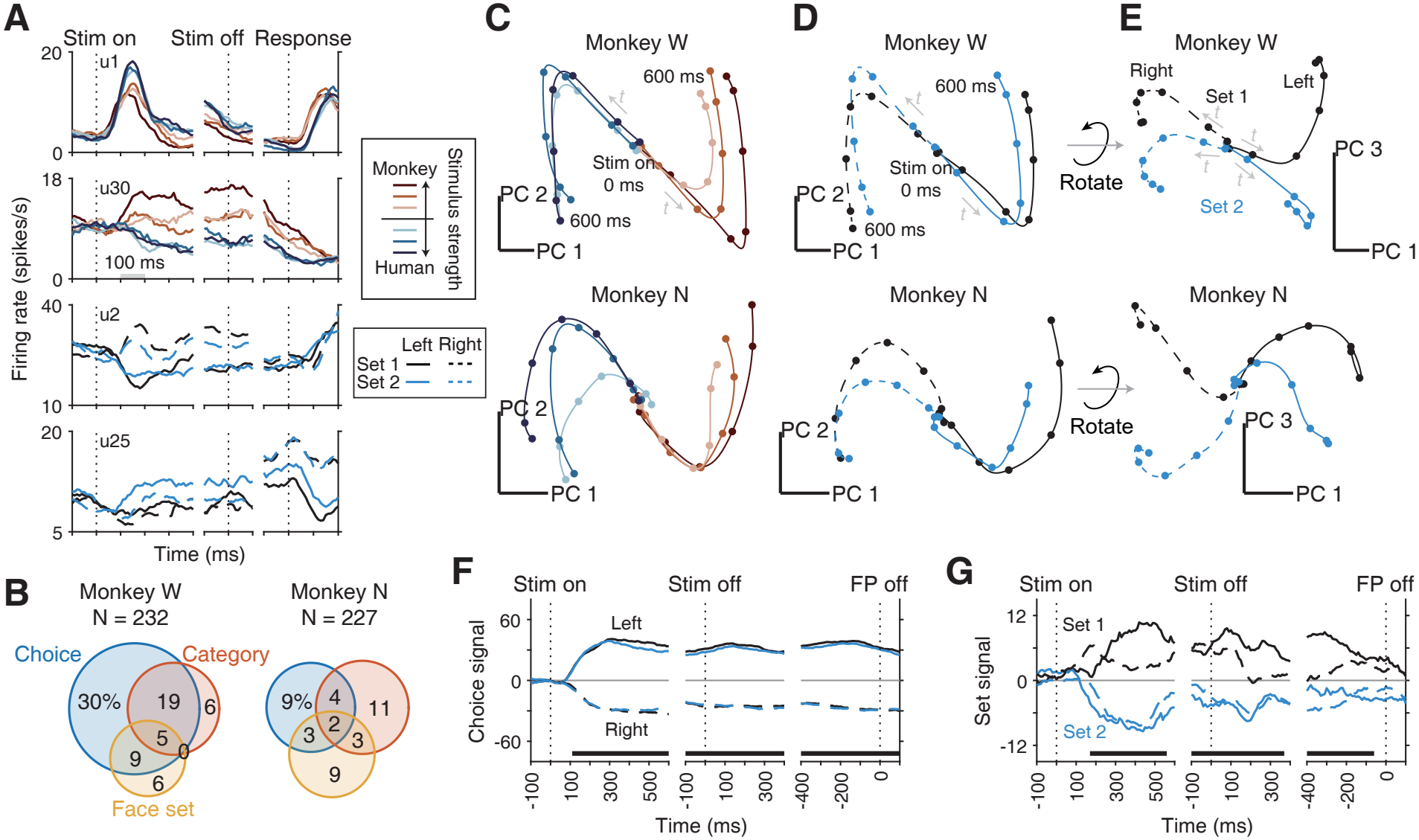
PFC encodes decision formation and two learned face sets in a dissociable manner. (**A**) Peri-stimulus time histograms (PSTHs) for four example units from monkey W illustrating diverse selectivity for stimulus strength, category, and face set. Data are from a session in which monkeys had fully learned sets 1 and 2. Only correct trials are included. See Supplementary Fig. 2A for example units from monkey N. (**B**) Venn diagram showing the overlap of percentage of units with significant main effects (three-way ANOVA) for choice (left vs. right), category (human vs. monkey), and face set (set 1 vs. set 2). (**C**) Principal component analysis (PCA) of population activity separated by two choices and three stimulus strengths revealed diverging rotational dynamics toward the two choices. Dots on a trajectory indicate a 100-ms interval. Only correct trials are included. An example session was chosen from each monkey. (**D, E**) In the same PC space as in (C), neural trajectories plotted separately for each face set reveal shared rotation dynamics across sets from one view (D) and clear separation of the face sets along another neural axis (E). (**F, G**) Demixed PCA (dPCA) performed at each epoch successfully dissociates signals encoding choice (F) and face set (G). The neural axes were estimated using 5-fold cross-validation, and the plots combine results from all the test folds. Thick black bars at the bottom indicate significant decoding (p < 0.05).

We next examined population dynamics in neural state space and found distinct encoding of stimulus category and face set. We first computed trial-average neural responses for each stimulus strength and applied principal component analysis (PCA) to visualize activity in the top two PCs. This revealed rotational dynamics that diverged toward two directions according to stimulus category (monkey or human), with stronger stimuli producing larger trajectory arcs (Fig. 2C). Similar patterns were observed in multiple previous studies (Aoi et al. 2020; Mante et al. 2013) and were interpreted as reflecting the transformation from sensory to choice representations (Luo et al. 2025a). When neural trajectories were plotted separately for each face set, they exhibited largely overlapping rotational structures in the first two PCs (Fig. 2D). However, along the third PC, we found clear separation of the population trajectories between the two sets (Fig. 2E).

To quantify the contributions of stimulus category (or choice) and set identity to population activity over the course of trials, we used demixed PCA (dPCA; Kobak et al. 2016) and identified axes in neural state space encoding each variable. The method successfully extracted signals that clearly separated category/choice and face set, as quantified using cross-validated trials (Fig. 2F, G). Critically, the set signal remained significant throughout the trial execution well after stimulus offset (Fig. 2G; black horizontal bars indicate significance). Throughout a trial, the category/choice axis and the set axis remained separated (Supplementary Fig. 2B). Thus, PFC population activity can be split into two components: a shared rotational structure reflecting decision formation, and a set-selective signal that persists in the same period.

### Neural activity across face sets comes closer while monkeys learn to generalize

Having characterized the neural geometry of two fully learned face sets, we next examined how this geometry evolved over the course of generalization learning. We first compared PC trajectories between early, intermediate, and late example sessions following the introduction of set 2 in monkey N (Fig. 3A), during which psychometric performance on the novel set improved progressively (Fig. 3B). The separation between trajectories of the two sets appeared to diminish with learning. To better visualize this trend, we plotted neural responses along the dPCA set axis (see Fig. 2G) and confirmed that the signal amplitudes systematically decreased across these stages (Fig. 3C).

**Figure 3:**
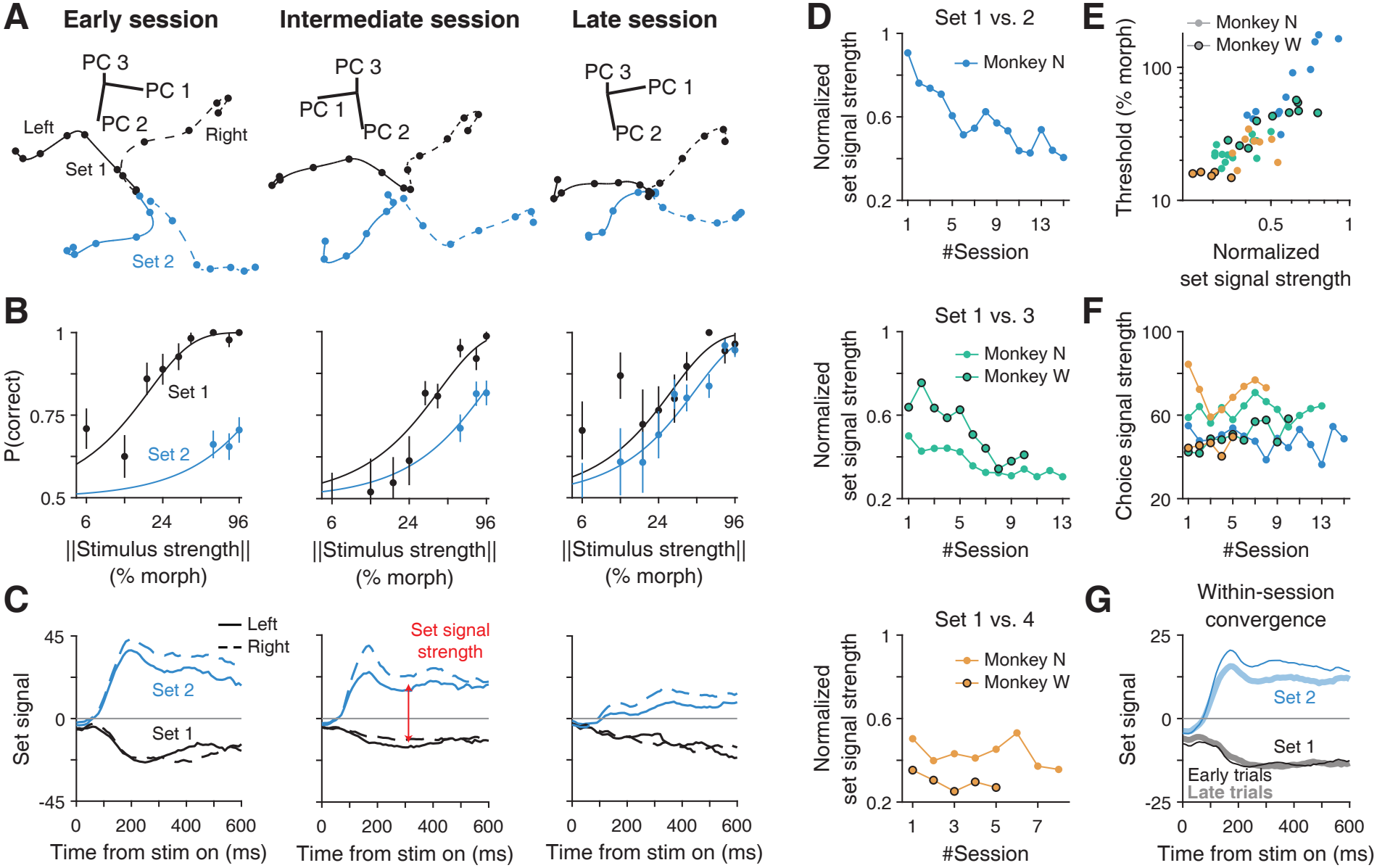
Neural population trajectories for novel sets approach those of the trained set during generalization learning. (**A**) Example PCA neural trajectories illustrating that the geometry of the trained and novel sets comes closer over learning. Panels show the 1st, 5th, and 10th sessions of set 2 learning from Monkey N. Trajectories spanned 0–600 ms after stimulus onset. PCA was performed independently for each session. (**B–C**) Behavioral improvement on the novel set (B) was accompanied by a progressive decrease in the face set signal estimated using dPCA (C). Error bars are S.E.M. across trials in panel B. (**D**) Face set signal strength decreased over learning for set 2 (top) and 3 (middle), while set signals for set 4 (bottom) did not. Set signal strength was defined in a 200–600 ms window after stimulus onset (red arrow in C). Values were normalized to the amplitude of the dPCA choice-axis signal for each session to account for session-to-session variability in overall signal magnitude; unnormalized values yielded similar results (Supplementary Fig. 3D). (**E**) Set signal strength was strongly correlated with behavioral performance for the novel set. Line colors correspond to the face sets shown in panel D. Dots indicate individual sessions. (**F**) Signals along the dPCA choice axis remained stable throughout learning, confirming the stability of chronic recording quality. (**G**) Set signals for the trained set remained stable during learning, while those for the novel set approached the trained one. To visualize this, we selected sessions in which the set signal significant decreased from the first to the second halves of trials (10 sessions from set 2, monkey N; Supplementary Fig. 3C) and averaged the set signals for each half across these sessions.

This reduction in set-selective signals was consistently observed when monkeys learned set 2 and 3 (Fig. 3D; Mann-Kendall test: monkey N, set 2, *τ* = *−*0.79, *p* = 5.0 *×* 10*^−^*^5^; monkey N, set 3, *τ* = *−*0.77, *p* = 3.2 *×* 10*^−^*^4^; monkey W, set 3, *τ* = *−*0.56, *p* = 0.032). For set 4, which monkeys could generalize immediately, set signals were already weak from the first session and showed no clear reduction (Fig. 3D; Mann-Kendall test: monkey N, set 4, *τ* = *−*0.14, *p* = 0.71; monkey W, set 4, *τ* = *−*0.40, *p* = 0.46). Consequently, set signal strength was strongly correlated with behavioral performance for the novel set (Fig. 3E; *r* = 0.81, *p <* 10*^−^*^10^). To verify that the decrease in set signals was not due to a gradual decline in the quality of chronic recording across sessions, we plotted signals along the dPCA choice axis and confirmed that choice-selective signals remained relatively stable throughout the same learning period (Fig. 3F). We further confirmed that set signals did not merely reflect differences in task difficulty by comparing neural responses at matched difficulty levels across sets based on monkey performance (Supplementary Fig. 3A). Indeed, when trials were split into different morph levels, they showed clearly different trajectories along the choice axis, while they were indistinguishable along the set axis (Supplementary Fig. 3B). Thus, the set signal does not reflect task difficulty, but it decreased as the monkeys learned to generalize the rule.

Did this convergence arise because neural responses to both face sets shifted toward each other or because responses to the novel set moved toward the stable representations of the well-trained set? To address this, we performed a within-session analysis, in which we could check the stability of neural representations by tracking the same neuronal population’s activity. During learning of set 2 in monkey N where a large reduction in the set signal occurred, we identified 10 out of 15 sessions in which we could see a significant decrease in set signals within a single session (*p <* 0.05; Supplementary Fig. 3C). Within these sessions, we compared set signals between the first and second halves of trials and found that the set 1 signal remained stable while the signal for the novel set shifted toward set 1 (Fig. 3G; change in set 2 signal: *−*4.52 *±* 0.95, *t*(9) = 4.78, *p* = 1.0 *×* 10*^−^*^3^, two-tailed *t*-test). These results indicate that the process was asymmetric: neural dynamics for the novel set gradually approached those of the well-trained set.

### Representational alignment, instead of category signal strength, correlates with behavioral improvement

To investigate how this geometry change influenced category encoding, we performed two complementary population decoding analyses (Fig. 4A). First, we computed category decoding accuracy (human versus monkey faces) using trials drawn from the trained and novel sets separately (“within-set decoding”, Fig. 4A left; decoder performance cross-validated across trials). If decoding performance for novel sets improves progressively over learning, this suggests that learning occurred through improved sensory encoding in visual areas or enhanced readout of sensory signals by the PFC. Second, we constructed a category decoder using set 1 trials and then tested its performance on novel set trials (“cross-set decoding”, Fig. 4A right), analogous to the cross-condition generalization performance previously used to demonstrate disentangled representations (Bernardi et al. 2020). If the convergence of neural geometry found in the previous section improved the alignment of category information between sets, this cross-set decoding performance should improve over learning.

**Figure 4:**
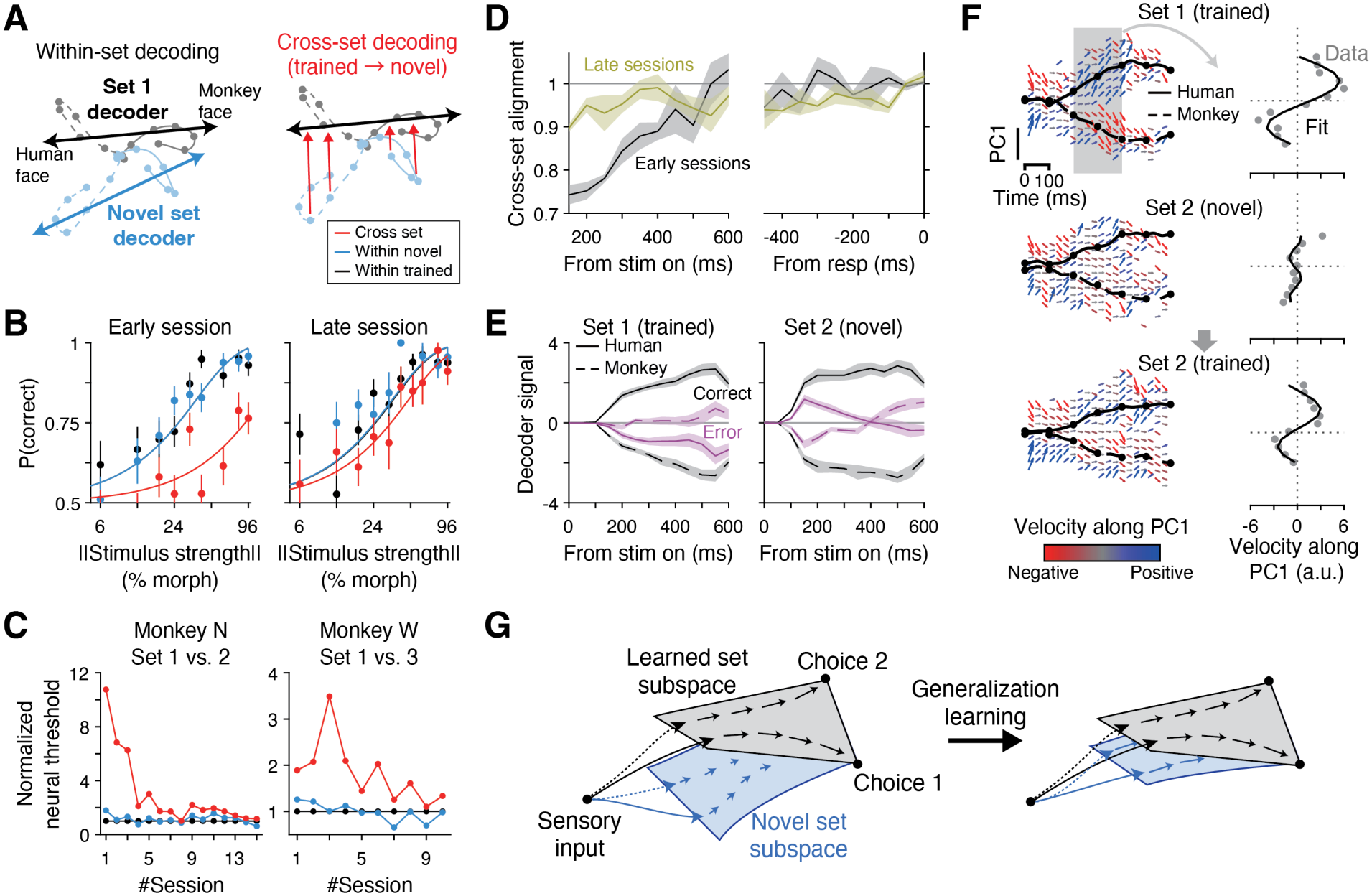
Learning aligns category encoding subspaces to enable cross-set generalization. (**A**) Three linear category (human vs. monkey) classifiers were constructed: within-set classifiers trained and tested on set 1 (black) or the novel set (blue), and a cross-set classifier trained on set 1 and tested on the novel set (red). Classifiers used spike counts in 200–400 ms from stimulus onset and included both correct and error trials. Similar results were obtained using correct trials only (Supplementary Fig. 4B). (**B**) Example early and late session (session 3 and 10 for set 3 from monkey W) performance. Within-set accuracy (cross-validated) was comparable between trained and novel sets, whereas cross-set accuracy was substantially lower early in learning. Error bars are S.E.M. across trials. (**C**) Within-set neurometric thresholds remained stable throughout learning, while cross-set thresholds decreased progressively. Thresholds are normalized to set 1 for each session; unnormalized results are in Supplementary Fig. 4A. (**D**) Cross-set alignment (relative performance of cross-set and within-set decoders of the novel set) was weaker during stimulus presentation early in learning (black; sessions 1–3 for set 2 from monkey N) but improved after learning (yellow; sessions 13–15). See Supplementary Fig. 4C for monkey W. Error bars are S.E.M. across sessions. (**E**) Correct-trial category decoders applied to error trials. For set 1 (left), error-trial projections diverged from correct trials from stimulus onset. For the novel set (right), error projections initially followed correct trials but reversed at ∼400 ms, suggesting an inappropriate category-to-choice transformation. See Supplementary Fig. 4D for monkey W. Error bars are S.E.M. across sessions. (**F**) Mean velocity of single-trial trajectories along the choice/category axis (PC1) over time. Set 1 trials (top) showed clear divergence toward the two choices, while set 2 trials (middle) exhibited weaker divergence before learning (session 1, monkey N). After learning (bottom; session 6), the set 2 pattern resembled that of set 1. Right panels show mean velocity in a 200–400 ms window fit by a sine curve. See Supplementary Fig. 4E–G for additional results. (**G**) Schematic. Trained and novel sets enter separate, misaligned PFC subspaces that converge onto a shared choice axis. As learning progresses, the subspace for novel sets becomes closer and better aligned to the trained one, supporting proper dynamics from category to choice encoding.

Strikingly, the within-set decoder revealed comparable category information between the trained and novel sets from the earliest sessions, well before the monkeys learned to generalize. Figure 4B shows the classification performance for each stimulus strength (neurometric curves) in two example sessions from early and late learning stages. The neurometric curves overlapped between the trained and novel sets (black and blue) regardless of the learning stage (*p ≥* 0.88 for both sessions, Wald *z*-test). To summarize performance across sessions, we computed a neurometric threshold (the stimulus strength corresponding to 81.6% decoding accuracy) and plotted its value normalized to that of set 1 (Fig. 4C; see Supplementary Fig. 4A for results without normalization). The within-set decoding performance on the novel set remained comparable to that of set 1 throughout learning.

In contrast, cross-set decoding accuracy improved progressively over sessions, indicating that category representations became better aligned between the trained and novel sets through learning. In the early example session (Fig. 4B left), cross-set decoding performance (red) was substantially lower than the within-set accuracy (*p <* 10*^−^*^10^, Wald *z*-test), but it approached the level of the within-set decoder by the later session (Fig. 4B right). Correspondingly, the cross-set neurometric threshold decreased over sessions, converging toward the level of within-set performance (Fig. 4C). These findings suggest that the behavioral improvement was due to improved alignment of category representations across sets rather than to the strengthening of category encoding within the PFC or upstream sensory areas.

This progressive increase in cross-set alignment was specific to early decision formation (Fig. 4B, C used 200–400 ms from stimulus onset), while population activity near the time of saccade was already aligned prior to learning (Fig. 4D). To quantify this, we plotted the cross-set alignment (the ratio between cross-set and within-set decoding accuracy of the novel set) using a sliding window. During stimulus presentation, cross-set alignment was poor in early sessions (black line; first 3 sessions) but improved in late sessions (yellow line; last 3 sessions), consistent with the above analysis. By contrast, as the monkeys’ response approached, the alignment rose and plateaued at comparable levels regardless of learning stage. Thus, neural population activity for the learned and novel sets forms misaligned trajectories initially during decision formation, but converges onto a shared encoding axis by the time of choice execution, suggesting that the choice itself is implemented through a common neural code even before generalization learning is complete.

Moreover, we found differences in neural trajectories for error trials between the trained and novel sets, suggesting distinct decision-making dynamics. We projected population activity from correct and error trials separately onto a category decoder axis created using correct trials at each time point for each face set (Fig. 4E). For correct trials in both sets, neural projections diverged clearly along this axis, consistent with the high within-set decoding performance (Fig. 4B, C). Error trials, however, showed strikingly different patterns between sets. For the trained set, error-trial projections were reversed relative to correct trials from stimulus onset onward, consistent with evidence accumulation models, where errors arise when the decision variable drifts toward the incorrect bound (Roitman and Shadlen 2002). By contrast, error trials of the novel set initially evolved in the same direction as correct trials. Only after *∼*400 ms did these trajectories diverge from the correct ones and reverse, leading to the wrong choice. This pattern suggests that errors in the novel set could have mainly arisen from an incorrect transformation between category and choice representations.

To further characterize the differences in decision-related dynamics between the trained and novel sets, we visualized the mean velocity of single-trial trajectories along the primary axis encoding category/choice (PC1) (Fig. 4F). Mean velocity was computed as the temporal derivative of single-trial population activity projected on this axis, averaged across trials at each position (see Methods). For the trained set, the resulting velocity field revealed a clear diverging pattern toward the two choices (Fig. 4F, top left). Hence, when the average velocity was plotted along this PC1 axis, it showed a sinusoidal pattern (Fig. 4F, top right). By contrast, the novel set showed weak and poorly diverging dynamics before learning (Fig. 4F, middle). As learning progressed, the novel set developed increasingly structured diverging dynamics resembling those of the trained set (Fig. 4F bottom, Supplementary Fig. 4E-G).

Taken together, these results provide a clear mechanistic interpretation of the generalization process (Fig. 4G). Sensory information of the trained and novel sets enters separate subspaces in the PFC state space with comparable encoding strengths. Earlier in training, these subspaces are distant and misaligned. In the trained subspace, population dynamics of different categories diverge reliably toward the appropriate choices encoded on the choice axis, whereas in the novel subspace, dynamics converge toward the same choice axis but through less-diverging dynamics, often terminating at the wrong choices. As generalization learning progresses, the novel subspace comes closer and aligns toward the trained subspace, and consequently, it acquires dynamics that reliably support correct stimulus-response mappings.

### Multi-dimensional input is needed to replicate the physiological observations in recurrent networks

The progressive generalization through the alignment of PFC dynamics raised a computational question: what properties of a decision-making network support this form of generalization? To address this, we constructed end-to-end network models that map raw face images to categorical choice outputs, allowing us to train them on the same stimuli and training schedule as the monkeys (Fig. 5A). Input face images were first processed by visual front-end models chosen to approximate IT-like face representations (Chang et al. 2021): either an active appearance model (AAM), a parametric face-feature model (Edwards et al. 1998) or CORnet-Z, a deep convolutional network (Kubilius et al. 2018). The resulting representations were then compressed into 20 dimensions through dimensionality reduction (see Methods) and passed to a decision-making module (a vanilla RNN) that produced one of two choices. During training, only the weights of the decision-making module were allowed to change.

**Figure 5:**
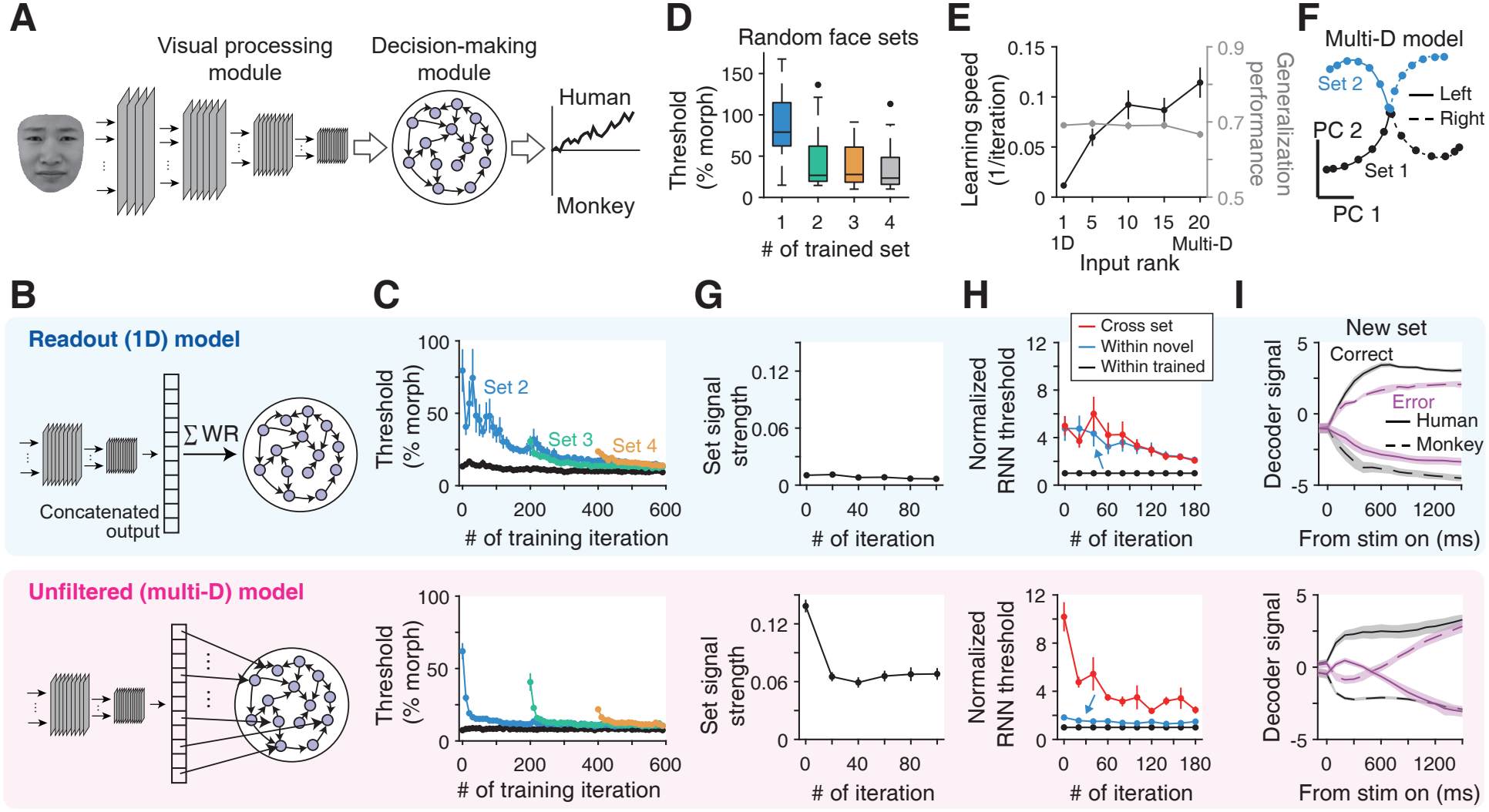
Network models require multi-dimensional sensory input to reproduce PFC population dynamics. (**A**) End-to-end network models that map raw face images to binary choices were constructed using various network architectures for visual processing and decision making. (**B**) Two major competing model architectures. The 1D readout model (top) computes a linear weighted sum of sensory signals (Σ_i_ W_i_R_i_ where i is each element of the visual module output) and passes it to the decision-making module. The multi-D input model (bottom) feeds a multi-dimensional sensory representation directly into the decision-making module. (**C**) Both models reproduced the patterns of behavioral generalization observed in monkeys. Error bars in C, G, H, I are S.E.M. across model instances. (**D**) The model generalization pattern was also largely invariant to which face sets were tested on the network. The panel shows the distribution of thresholds across 20 random face sets after training specific numbers of face sets. The performance quickly plateaued with training of 2-3 sets. (**E**) Increasing the rank of sensory input does not improve generalization performances (gray) but substantially speeds up the learning (black). Error bars indicate 95% confidence intervals. (**F**) Activity of the multi-D model’s RNN yielded neural geometry that qualitatively matched the PFC data (Fig. 2E). (**G**) Set signal strength in the RNN gradually decreased over generalization learning in the multi-D model (bottom; compare Fig. 3D), while it remained small in the 1D model (top). (**H**) The 1D model exhibited poor category-decoding accuracy on the novel set (top, blue arrow), whereas the multi-D model had good decoding accuracy on the novel set throughout learning (bottom; compare Fig. 4C). (**I**) The multi-D model’s RNN showed a reversal in activity in error trials for novel sets, consistent with neural data (Fig. 4E).

Using this framework, we compared two architectures for the decision-making module (Fig. 5B): one reading out a task-relevant 1-dimensional projection of the sensory representation (“1D readout model”), and one receiving the full-dimensional sensory representation directly (“multi-dimensional (multi-D) input model”). The 1D model reflects the common view that perceptual learning and categorization are achieved through learning an appropriate readout of sensory cortical responses by downstream circuits (Law and Gold 2009; Majaj et al. 2015). This assumption, however, is discordant with our finding that PFC encoded face categories in untrained sets even before learning. We therefore considered the multi-D model as an alternative.

Both models learned to generalize the face categorization rule in a manner similar to the monkeys, but at different speeds (Fig. 5C). After training on set 1 alone, both models failed to generalize to set 2. Generalization to set 3 improved substantially after training on set 2, and generalization to set 4 improved further (Fig. 5C). This pattern held regardless of which face sets were tested at each learning stage (Fig. 5D), speaking against the possibility that the progressive improvement in generalization was merely due to similarities between particular sets. Such a generalization pattern therefore likely reflects the intrinsic distributional structure of human and monkey face images within visual feature space, which supports few-shot generalization (Sorscher et al. 2022; Wakhloo et al. 2026). However, the 1D model showed a noticeably slower learning speed for each set (Fig. 5C). Increasing the input rank of the RNN from 1D to 20D (i.e., multi-D) led to a monotonic improvement in learning speed (Fig. 5E).

Furthermore, the RNN of the multi-D model produced response patterns qualitatively similar to PFC population activity across a variety of metrics, whereas the 1D model did not. Projecting RNN population activity of the multi-D model onto PC space revealed rotational dynamics diverging toward two choices, alongside a separate dimension encoding face set (Fig. 5F), matching the geometry observed in the neural data (Fig. 2E). In the multi-D model, the separation of activity between face sets decreased systematically with learning (Fig. 5G, bottom). Because the multi-D model’s RNN receives unfiltered sensory signals, it retained category information for both trained and novel sets throughout learning (Fig. 5H, bottom, blue line); learning instead improved the alignment between them (Fig. 5H, bottom, red line). In novel-set error trials, activity patterns reversed from early category-congruent to late choice-congruent responses (Fig. 5I, bottom), consistent with PFC activity (Fig. 4E). By contrast, the 1D model failed to reproduce any of these signatures. It did not show strong set-selective signals from the outset (Fig. 5G, top), and the category of novel face sets was poorly represented before learning (Fig. 5H, top, blue line), likely because task-relevant information was filtered out at the RNN’s input.

In summary, these modeling results point to two main takeaways. First, models with different architectures could learn to generalize a categorization rule in a manner similar to monkey behavior using the same face stimuli (Fig. 5C; Supplementary Fig. 5), suggesting that this pattern of generalization naturally arises from the distributional structure of human and monkey images in face-feature spaces. Second, multi-dimensional sensory input to the decision-making system is key to reproducing the neural results. The multi-D model also learned to generalize faster, demonstrating its behavioral advantage (Fig. 5E).

### Structural representation of task-irrelevant information persists separately from decision formation

So far, we have studied neural representations during generalization training, but how do neural dynamics look when the monkeys fully learn to generalize the rule to many faces? After the generalization training, we conducted an additional experiment in which we presented 40 novel face images sampled from a parametric face space. Projecting neural trajectories of individual faces onto a PC space revealed shared rotation dynamics for decision formation across all identities (Fig. 6A, Supplementary Fig. 6A), while there were substantial high-dimensional signals outside this plane (Fig. 6B). Representational similarity analysis (RSA) of population responses during stimulus presentation revealed a clear geometrical structure: face identities within each species were organized (Fig. 6C) in a manner consistent with the parametric face distribution in the active appearance model (Fig. 6D; Kendall’s tau = 0.22 for human faces, 0.21 for monkey faces). This population identity encoding resembled the patterns of internal representations in the trained multi-D model more than those of the 1D models performing the same task (*t*(38) = 13.0, *p <* 10*^−^*^10^, two-tailed *t*-test). These results provide additional evidence supporting multi-dimensional inputs to decision-making circuits.

**Figure 6:**
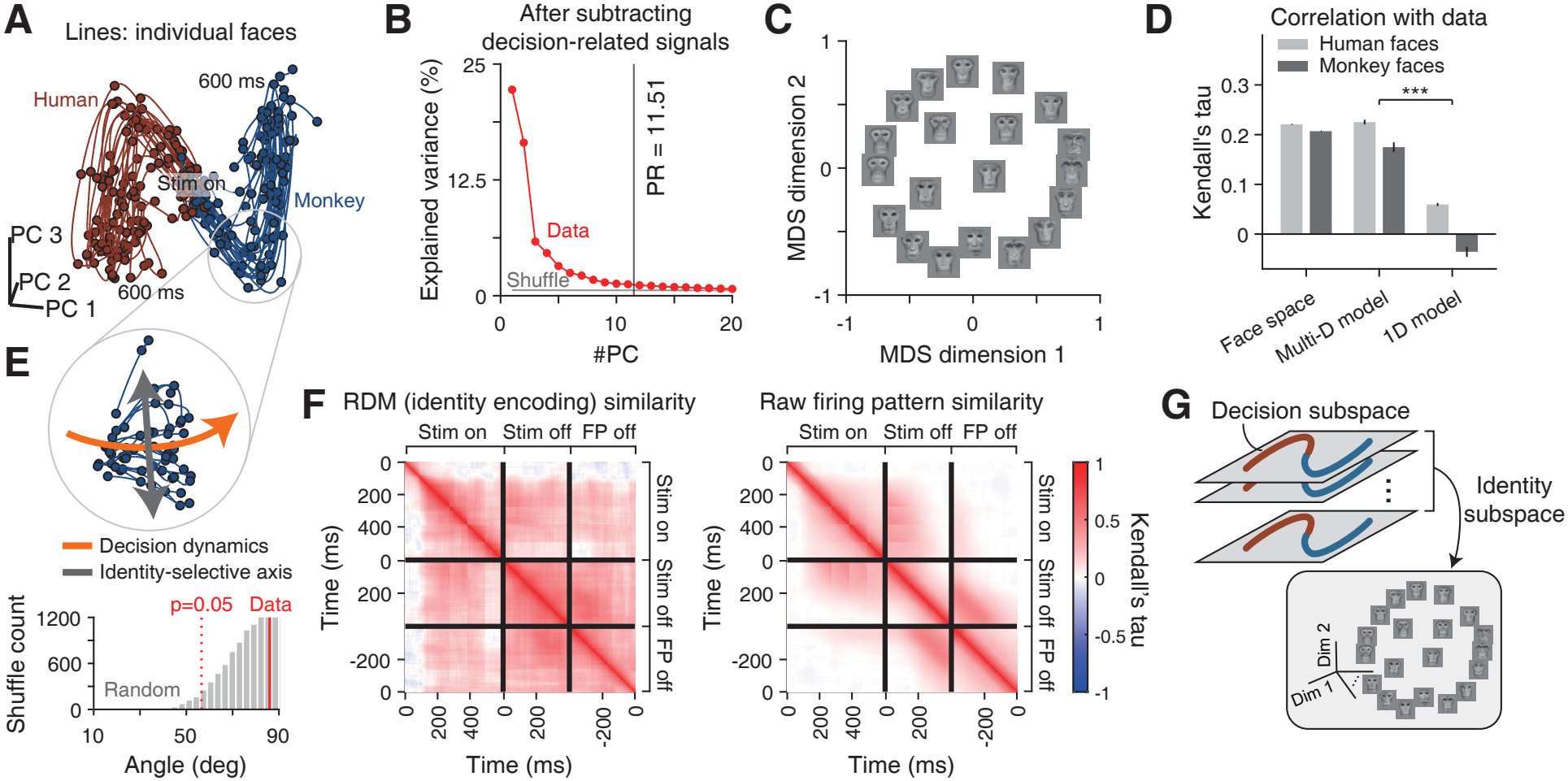
PFC maintains structured representations of task-irrelevant, face identity information separately from the decision subspace throughout task execution. (**A**) After completing generalization training, monkeys classified 20 novel human and 20 monkey faces with near-perfect accuracy. PCA revealed shared decision-making dynamics across all faces (one trajectory per face). Data are from a representative session from Monkey N. See Supplementary Fig. 6A for Monkey W. (**B**) Neural variance orthogonal to the decision-making plane (A) was high-dimensional, as evidenced by multiple eigenvalues exceeding those obtained from a null distribution made by shuffling conditions and units. The participation ratio (PR) quantified the effective dimensionality of population variance (Eq. 8). Results are from monkey N; see Supplementary Fig. 6B for monkey W. (**C**) Multidimensional scaling (MDS) of representational dissimilarity matrices (RDMs) computed from population activity during 200–400 ms after stimulus onset. Results are shown for monkey face responses in monkey N as an example. Distances between faces reflect the dissimilarity of evoked population responses. (**D**) RDM correlations between neural activity and the parametric face space (active appearance model) or RNN activity, calculated separately for human and monkey faces. The multi-D model showed significantly higher correlations than the 1D model. Error bars indicate S.E.M. across 10 model instances. ***, p < 0.001. (**E**) The angle between the velocity of decision formation dynamics (orange arrow in inset) and the axis best separating facial identities (gray arrow) was near 90 °in the top 12 PC space (bottom, red line; the number of PCs was determined by the PR analysis). The null distribution was made by randomly sampling two vectors in the same space. (**F**) RDM correlations computed over time revealed a stable representational geometry of facial identity throughout task execution, persisting well after stimulus offset until near the time of the behavioral response (left), whereas raw firing-rate patterns changed dynamically over time (right), indicating a dynamic population code. Results are shown for monkey-face RDMs in monkey N; similar results were obtained for the other cases (Supplementary Fig. 6D, E). (**G**) Schematic. PFC maintains a high-dimensional structural representation of task-irrelevant face identities in a subspace separate from that encoding decision formation.

This face identity information was maintained through non-stationary dynamics whose major axes were near orthogonal to the decision-related signals throughout a trial. The velocity of neural trajectories averaged across faces (orange arrow in Fig. 6E inset) had a near 90°angle from the axis best dissociating face identities (gray arrow in Fig. 6E inset). Representational dissimilarity matrices (RDM) of face identities computed at individual time points remained mutually correlated over the course of the trial until near the time of saccadic response (Fig. 6F left), indicating a stable geometric structure of identity representations over time. However, when we compared raw firing-rate matrices (*N* units *×* 20 faces within the same category), the structure was not preserved over time (Fig. 6F right). Thus, the encoding of facial identity was not instantiated as persistent identity selectivity of individual neurons but instead embedded in non-stationary neural dynamics. Together, PFC maintains a structured, high-dimensional representation of task-irrelevant identity information separately from decision-formation dynamics, supporting category generalization (Fig. 6G).

## Discussion

While invariant encoding of object categories in sensory cortex is considered a key substrate for perceptual generalization (Kar and DiCarlo 2024), whether and how downstream decision-making circuits contribute to generalization remains much less understood. Given that the PFC is proposed to be responsible for the flexible routing of sensory signals in perceptual tasks (Charlton and Goris 2024; Mante et al. 2013; Miller and Cohen 2001), we investigated how PFC representations are modulated as animals learn to generalize a categorization rule. We found a highly interpretable account of the generalization process in monkey PFC. Behaviorally, monkeys initially performed poorly on novel category exemplars but improved progressively with more experience (Fig. 1). During this learning, PFC population activity showed shared yet distinct dynamics between learned and novel category exemplars (Fig. 2), which gradually came closer over the course of learning (Fig. 3). Meanwhile, the encoding strength of novel stimuli did not improve but instead its encoding direction progressively aligned toward that of the learned set (Fig. 4B, C). Concomitantly, dynamics for the novel set became more similar to those of the learned pattern (Fig. 4F). Network modeling revealed that replicating this pattern required aligning multi-dimensional inputs in decision-making networks rather than adjusting a 1D weight for sensory readout (Fig. 5). Consistent with this, PFC maintained geometrically structured, multi-dimensional face identity representations throughout decision formation even after full generalization (Fig. 6). Together, the findings demonstrate that perceptual generalization is achieved by progressively aligning population geometry across sensory inputs, enabling the use of proximal computational resources in neural state space.

Our behavioral paradigm provides an ideal assay for examining how the brain progressively discovers a shared categorization rule. Although our monkeys had extensive prior experience interacting with humans and other monkeys, the hidden rule (species categorization) likely remained ambiguous from a single face set alone, as the monkeys could rely on any feature incidentally correlated with a particular face image. With exposure to more sets, monkeys gradually improved their ability to classify novel sets immediately. Notably, qualitatively similar gradual generalization emerged across a variety of network models using IT-like face representations (Fig. 5C, Supplementary Fig. 5), and this pattern was robust to specific choices of face sets (Fig. 5D). We therefore propose that the statistical structure of human and monkey face distributions in IT-like feature spaces constrains the learning trajectory, consistent with theoretical accounts of few-shot generalization (Sorscher et al. 2022; Wakhloo et al. 2026). An alternative possibility is that animals actively inferred the correct rule after encountering new sets; however, such an active inference mechanism was not necessary to reproduce the behavioral patterns in the models.

During the generalization training, we observed progressive alignment of decision-making dynamics from novel face sets toward those of the learned set. Within each task, rotational neural trajectories diverged toward each choice, as observed in previous studies (Luo et al. 2025a; Mante et al. 2013). These dynamics likely reflect the transformation from sensory-driven signals to choice commitment or motor-related signals (Luo et al. 2025a), supported by our observations of greater inter-set misalignment at earlier task epochs (Fig. 4D) and characteristic error-trial dynamics (Fig. 4E). This interpretation is also consistent with recent studies that demonstrated the transition from category to choice encoding in macaque PFC (Charlton and Goris 2024; Wang et al. 2026). Interestingly, visualization of single-trial population dynamics as a vector velocity field revealed weaker divergence toward the two choices for novel sets (Fig. 4F). As the subspace for the learned and novel stimuli aligned, the dynamics became more similar to those of the learned stimuli. These findings suggest that alignment of task variables in neural state space (Bernardi et al. 2020; Courellis et al. 2024) improves task performance by engaging shared neural dynamics— a mechanism that supports task generalization in the form of meta-learning (Goudar et al. 2023; Sun et al. 2026; Tian et al. 2026; Wójcik et al. 2026). Thus, our results offer a mechanistic account of how disentangled neural representations facilitate task learning and generalization, linking representational geometry and computation.

While we have clearly observed the change in decision-making dynamics in the PFC, the present results remain agnostic about where exactly generalization occurred in the brain’s circuits. Behavioral improvement was not accompanied by an increase in stimulus encoding strength (Fig. 4B, C), arguing against a primary role of enhanced representation in upstream sensory areas (De Baene et al. 2008; Pearl et al. 2024; Sigala and Logothetis 2002; Wang et al. 2025) or filtering of task-relevant sensory signals at the entry into the decision-making circuits (Freedman et al. 2001; Law and Gold 2008; Mack et al. 2020; Pan and Sakagami 2012). Thus, the results argue against the possibility that the PFC only receives the outcome of generalization and merely encodes the choice evidence, or decision variable. However, we do not exclude the possibility of representational changes in sensory areas. Although face species information should already be encoded in the IT cortex prior to task training (Sigala et al. 2011), whether this encoding became more categorical or geometrically aligned through learning remains an open question. Earlier works suggest some learning effects in the IT, but they were less pronounced than those in the PFC (Freedman et al. 2003); thus, a likely scenario is concurrent changes across multiple brain regions. Such changes allow the information to flow into nearby subspaces in the PFC, leading to the appropriate stimulus-response association across exemplars.

A key architectural constraint required to explain these PFC responses is the influx of multi-dimensional sensory input, rather than selective readout of task-relevant information (Fig. 5). While the encoding of task-irrelevant information in PFC has been repeatedly reported (Lauwereyns et al. 2001; Mante et al. 2013; Pu et al. 2024), we quantitatively demonstrated that the magnitude of category information was equivalent between trained and untrained stimuli (Fig. 4B). A critical question is why the literature shows discordant findings regarding the suppression of task-irrelevant signals in PFC (Flesch et al. 2022; Langdon and Engel 2025; Rainer et al. 1998). One possibility is that the degree of suppression depends on the nature of task-relevant and -irrelevant signals. When the brain must select among distinct sensory features (e.g., visual versus auditory), top-down control can act on anatomically distinct brain regions (Wimmer et al. 2015), whereas fine-grained adjustment of feature selection—such as selecting between relevant and irrelevant facial identities—may be far more difficult to implement through top-down suppression alone (Luo et al. 2025b; MacDowell et al. 2022). We also found that the model with multi-dimensional input improved generalization performances faster than the 1D model (Fig. 5E), suggesting its behavioral advantage. Yet another advantage for encoding task-irrelevant signals might be that they can be easily accessed once they become task relevant (Rigotti et al. 2013; Fig. 6). Whether such representations actually facilitate learning of new tasks remains an important question for future work.

The present study provides empirical evidence bridging two influential frameworks: the disentangled geometry of task-variable encoding in neural state space (Bernardi et al. 2020; Courellis et al. 2024) and the dynamical landscapes underlying decision formation (Genkin et al. 2025; Luo et al. 2025a; Mante et al. 2013). By tracking population dynamics as monkeys learned to generalize a perceptual rule, we have shown that the alignment of encoding subspaces enabled the recruitment of proximal decision-making dynamics across sensory inputs. This bridge between representational geometry and decision dynamics offers a unified framework for understanding how the brain flexibly adapts learned computations to novel contexts across a wide range of cognitive domains.

## Acknowledgment

We thank Roozbeh Kiani, Bin Min, Sukbin Lim, and Xiong Xiao for the comments on earlier versions of the manuscript. This work was supported by the Strategic Priority Research Program of the Chinese Academy of Sciences (XDB1010202), Brain Science and Brain-like Intelligence Technology-National Science and Technology Major Project (Grant No. 2021ZD0203703), National Natural Science Foundation of China (Grant No. 32371077 and No. W2432019), and Shanghai Municipal Science and Technology Major Project (Grant No. 2019SHZDZX02).

## Data and code availability

Data and code used in this study will be made publicly available upon official publication.

## Methods

### Subjects and experimental apparatus

Two macaque monkeys (Macaca mulatta; males, 6 and 10 years old, 8 and 12 kg) were trained to perform a face discrimination task. All experimental procedures conformed to the National Institutes of Health *Guide for the Care and Use of Laboratory Animals* and were approved by the Animal Care Committee at Center for Excellence in Brain Science and Intelligence Technology (Institute of Neuroscience), Chinese Academy of Sciences.

During behavioral tasks, monkeys were seated in a semi-dark room with their heads fixed by a surgically implanted head post. Visual stimuli were controlled using Psychophysics Toolbox (Brainard and Vision 1997) and MATLAB (v2019b, MathWorks, MA, USA) and were presented on a cathode ray tube monitor (Sony Multiscan G420; refresh rate, 75 Hz; resolution, 1024 *×* 768 pixels) with a fixed viewing distance (57 cm). Eye movements were monitored using a high-speed infrared camera (Eyelink, SR-Research, Ottawa, Canada) at a sampling rate of 1 kHz.

### Face categorization and generalization task

Each trial began when a monkey fixated on a central fixation point (FP; size, 0.3*^◦^*). After a variable delay (truncated exponential distribution; 200–500 ms; mean, 284 ms), two red circular targets (size, 0.5*^◦^*) appeared on opposite sides of the FP (eccentricity 7.0*^◦^*). Following another delay (truncated exponential distribution; monkey N: 250–500 ms; mean, 319 ms; monkey W: 100–250 ms; mean, 142 ms), a face stimulus—a morph intermediate between a human and a monkey face— was presented at screen center. Stimulus size varied trial-by-trial (width, 4.0*^◦^*–6.3*^◦^*; mean, 5.0*^◦^*) to prevent monkeys from exploiting local image features for categorization. The stimulus remained on screen for a variable duration (truncated exponential distribution; 213–1,067 ms; mean, 434 ms), after which a go delay period followed (truncated exponential distribution; 500–1000 ms; mean, 625 ms). The FP then disappeared, cueing the monkey to report the perceived face category (human versus monkey) by making a saccade to one of the two targets. Distinct sound feedback and reward juice were given for the correct response. For the stimulus at the category boundary (0% morph level; see below), reward was delivered on a randomly selected half of trials.

We created multiple morph continua, each generated from a pair of human and monkey face identities sampled from human and monkey face spaces (Fig. 1B). The construction of these face spaces followed the procedure of Chang and Tsao (2017). For the human face space, 109 human face photographs were obtained from the Tsinghua Facial Expression database (Yang et al. 2020), Radboud database (Langner et al. 2010), and FEI database (https://fei.edu.br/cet/facedatabase.html). Each database grants permission to present the images in a paper. For each image, we defined 87 anchor points to parameterize face shape (anchor positions) and appearance (pixel texture within triangles tessellated by the anchors). Principal component analysis (PCA) was then applied separately to the shape and appearance parameters to obtain the top 25 PCs of each, yielding a 50-dimensional (50D) human face space (Chang and Tsao 2017). An analogous procedure was applied to 80 photographs of monkey faces obtained at our institute, PrimFace database (https://visiome.neuroinf.jp/primface), Macaque Faces database (Witham and Bethell 2019), and online (iStock and Unsplash). It yielded a 50D monkey face space. For the main experiments, we sampled four human and four monkey faces from these spaces to ensure diversity in shape and appearance. Later, we sampled additional faces from the same spaces for a control experiment (see below). None of the sampled faces resembled any laboratory personnel or animals. The four pairs of human-monkey faces were then morphed to generate the four stimulus sets used in the experiments.

To generate each morph continuum, we used the same anchor points defined for the face spaces. Following the procedure of previous studies (Luo et al. 2025b; Okazawa et al. 2021b,a), we linearly interpolated the anchor positions and the pixel values within the triangles defined by the anchors using a custom program. The monkey and human prototypes were defined as *−*100 and 100% morph, respectively, and the following 19 morph levels (stimulus strengths) were used: *−*96%, *−*80%, *−*60%, *−*40%, *−*32%, *−*24%, *−*18%, *−*12%, *−*6%, 0%, 6%, 12%, 18%, 24%, 32%, 40%, 60%, 80%, and 96%. To confirm that monkeys accumulated sensory evidence over time, we also introduced rapid, small fluctuations in stimulus strength during each presentation (Fig. 1A, inset). Stimulus strength was manipulated independently in three facial regions (eyes, nose, and mouth), updated every 106.7 ms (8 monitor frames) by drawing from a Gaussian distribution with 20% standard deviation (Okazawa et al. 2021b,a). To make this fluctuation subliminal, we interleaved a noise mask between each frame. Psychophysical reverse correlation on behavioral data showed a gradual decrease in amplitude over time, consistent with previous reports of similar patterns that could be fit by an evidence accumulation model (Okazawa et al. 2021a).

To track how monkeys learned to generalize the categorization rule across stimulus sets, we introduced sets sequentially, following a fixed protocol (Fig. 1C). Monkeys were first trained on set 1 alone until they fully acquired the stimulus-response associations and reached a performance plateau (around 20% morph). We then introduced the subsequent sets. For direct comparison of neural responses, set 1 and a novel set were presented within the same recording session, interleaved in *∼*100 trial blocks without explicit cueing. This interleaving protocol was applied sequentially: set 2 was interleaved with set 1 until its threshold plateaued, followed by set 3 and set 4, each interleaved with set 1. For monkey N, a Utah array was implanted after set 1 training, and recordings were performed during all subsequent training. For monkey W, a Utah array implantation occurred after completing set 2 training, which was performed without interleaving with set 1. After collecting neural data with sessions interleaving the learned set 1 and 2 (Fig. 2), we introduced set 3 and 4 during recording. The difference was due to our early exploration of experimental protocols. In total, we collected 106 main sessions (monkey W: 39 sessions, 47,577 trials; monkey N: 67 sessions, 59,359 trials).

After the monkeys had fully learned all four stimulus sets, we further assessed generalization using 40 additional face images (20 human and 20 monkey faces; Fig. 6). Candidate faces were first generated by sampling 40 human and 40 monkey faces from the face spaces. To ensure the coverage of the neural response space, we recorded PFC responses to all candidate faces during passive fixation in monkey W, clustered the candidates into 20 groups for each species based on the evoked population activity, and selected the face nearest to each cluster centroid—yielding 20 human and 20 monkey images. The same 40 images were used for monkey N. During the categorization task, stimuli were randomly drawn from these 40 faces, and monkeys were required to report the category, as in the main task. In total, we collected 8 sessions for the 40-face task (monkey W: 4 sessions, 3,512 trials; monkey N: 4 sessions, 3,600 trials).

### Neural recording

Each monkey was surgically implanted with a 96-channel Utah array (electrode length, 1 mm; spacing, 0.4 mm; Blackrock Microsystems, UT, USA) for chronic population recordings from the right ventrolateral prefrontal cortex (vlPFC) located anterior to the arcuate sulcus and ventral to the principal sulcus. Implantation sites were determined by structural magnetic resonance imaging acquired prior to implantation. Proximal regions have been shown to exhibit strong visual responses to faces and objects in previous studies (Mergan et al. 2025; Rose and Ponce 2024; Sharma et al. 2024). Neural signals were sampled at 30 kHz using an acquisition system (CerePlex Direct, Blackrock Microsystems). All sessions were sorted offline using Plexon Offline Sorter (Plexon Inc., TX, USA). Units with a mean firing rate below 1 spike/s during *−*100 to 600 ms from stimulus onset were removed from analysis. We collected 218 *±* 11 (mean *±* S.D.) and 214 *±* 17 single and multi-units per recording session from monkey W and N, respectively. All analyses were performed on both single- and multi-unit combined.

Prior to the main experiments, we performed a memory-guided saccade task to determine target locations for the face categorization task. After monkeys fixated on a central FP, a target was briefly presented for 100 ms at one of eight peripheral locations (eccentricity, 7*^◦^*). Monkeys were required to maintain fixation throughout a subsequent delay period (truncated exponential distribution; 500–950 ms) until FP offset and then make a saccade to the remembered target location. We identified channels exhibiting significant direction selectivity and determined the location of one target by averaging the preferred angles of these channels (150*^◦^* in standard polar coordinates for both monkeys). The second target was placed at the opposite location.

### Behavioral data analysis

To quantify behavioral performance across training sessions (Fig. 1E), we estimated the discrimination threshold for each face set and session by fitting a logistic function to behavioral choices:

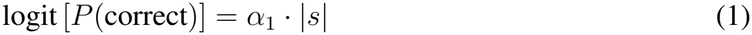

where *s* denotes the morph level (ranging from *−*1 to 1) and *α*_1_ is a regression coefficient corresponding to the slope of the psychometric function. The discrimination threshold was defined as the stimulus strength at which the fitted function predicted 81.6% accuracy.

### Neural data analysis

#### Peri-stimulus time histograms

Peri-stimulus time histograms (PSTHs) in Figure 2A were smoothed using a 100 ms-width boxcar filter. The PSTHs aligned to stimulus onset were cut off at 100 ms after stimulus offset. When aligned to stimulus offset, they were cut off between 100 ms after stimulus onset and 100 ms before FP offset. And when aligned to the response, they were cut off at 100 ms after stimulus offset. In this way, we focused our analysis on decision formation, decision maintenance, and motor output in each of the three epochs, respectively.

#### Evaluation of single-unit selectivity

We used three-way analysis of variance (ANOVA) to quantify the selectivity of recorded units (Fig. 2B). The ANOVA was conducted on three task variables: choice (left/right), category (human/monkey), and face set (trained/novel). Both correct and error trials were included to dissociate category- and choice-selective signals. We counted spikes within 200–400 ms after stimulus onset for each trial and each unit. Statistical significance was determined using a Bonferroni-corrected threshold (*α^′^* = 0.0167) to account for multiple comparisons. The figure shows the results of one example session, but the results were qualitatively similar across sessions.

#### Principal component analysis

In Figure 2C–E, 3A, and 6A, population neural dynamics were visualized using principal component analysis (PCA) applied to trial-averaged PSTHs. For each unit, PSTHs were smoothed with a 100-ms boxcar filter and detrended by subtracting the condition-averaged value for each unit and time point. The grouping of trials differed across figures. In Figure 2C, trials were averaged across six levels of stimulus strength (*−*100%–*−*48%, *−*48%–*−*24%, *−*24%–0%, 0%–24%, 24%–48%, 48%–100%), collapsed across face sets. In Figure 2D–E and 3A, trials were split by two choices and two face sets, yielding four conditions. In Figure 6A, trials were separated for 40 stimulus identities.

PC coefficients were determined from PSTHs within 250–600 ms after stimulus onset. For each unit, responses across conditions were concatenated into a single vector and assembled across units into a population response matrix of dimensions T *×* C rows and N columns, where T is the number of time points, C is the number of conditions, and N is the number of units. Neural trajectories were then visualized by projecting PSTHs within 0–600 ms after stimulus onset onto the top two or three PCs.

#### Demixed principal component analysis

To dissociate neural axes encoding decision formation and face set, we performed demixed principal component analysis (dPCA; Kobak et al. 2016). Correct trials were split by two choices and two face sets, yielding PSTHs arranged in a two-by-two factorial design suitable for dPCA. We did not distinguish category from choice, as our goal was to isolate overall decision-related dynamics from set-selective signals. Because decision-related dynamics were rotational and non-stationary (Fig. 2C), dPCA was performed separately for three epochs (Fig. 2F, G): windows aligned to stimulus onset, stimulus offset, and FP offset. The regularization parameter was optimized by maximizing dPCA reconstruction performance on held-out trials in 10-fold cross validation (Kobak et al. 2016). Significance bars in Figure 2F, G were derived from a permutation test (100 shuffles) in which trial labels were randomly reassigned across conditions to estimate chance-level decoding performance. To ensure that neural activity projected onto different dPCA axes was directly comparable, we normalized each dPCA decoder vector to unit length. Population signals along each dPCA axis were plotted using 5-fold cross-validation to confirm their reliability (Fig. 2F, G). In Figure 3, set and choice signals were calculated as the difference in dPC scores between two conditions along each task-variable axis at 200–600 ms from stimulus onset. To account for the fluctuation in recording quality across sessions, the set signals in Fig. 3D, E were normalized by the choice signals of the same sessions. Raw dPCA set signals were presented in Supplementary Fig. 3D.

#### Population classifier analysis

To quantify the strength and alignment of category representations between face sets, we performed a classifier analysis that quantified the ability of the neural population to classify face categories (human versus monkey). For Figure 4B, C, spike counts for each unit were calculated over a 200–400 ms window following stimulus onset. We used logistic regression with lasso regularization. The weights were obtained by minimizing the penalized negative log-likelihood:

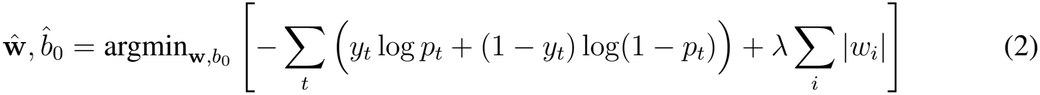

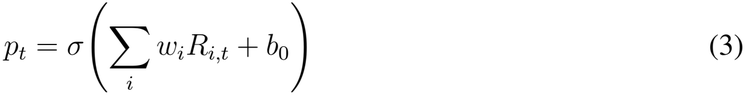

where *p_t_* is the predicted probability that category is human on trial *t*, *σ*(*·*) is the logistic function, *R_i,t_* denotes the spike count of unit *i* on trial *t*, *y_t_ ∈ {*0, 1*}* is the true category label, *w_i_* is the regression weight for unit *i*, *b*_0_ is a bias term, and *λ* controls the strength of the lasso penalty, which was determined using 5-fold cross-validation. We performed the analysis using both correct and error trials (Fig. 4B, C) or correct trials only (Supplementary Fig. 4B), and confirmed qualitatively similar results. The classifier performance was defined as the proportion of trials on which the true category was correctly predicted (Fig. 4B).

We examined two types of classifier (Fig. 4A): (1) within-set classifier, in which trials from a single face set were used to train the decoder and evaluate its performance with 5-fold cross-validation, and (2) cross-set classifier, in which the decoder was trained on trials from the well-trained set (set 1) and evaluated on trials of a novel set. For the cross-set classifier, no cross-validation was required as training and test trials were drawn from different sets. Classifier performance was quantified using a neural threshold, defined as the stimulus strength corresponding to 81.6% classifier accuracy (Fig. 4C). This was determined by fitting a logistic function to the classifier accuracy computed for each stimulus strength (see Fig. 4B for example sessions).

To track the alignment of decision-making signals between face sets over the course of the trials, we also applied the classifier analysis over time (Fig. 4D). Population activity was extracted using a 100-ms sliding window with a 50-ms step, aligned either to stimulus onset or to behavioral response. For each session, we summarized decoding accuracy as the mean correct rate across all stimulus strengths of the fitted neurometric function, so as to account for variation in stimulus strengths across sessions. We quantified cross-set alignment as the cross-set decoding accuracy divided by the within-set decoding accuracy of the novel set. To assess the effect of learning, this cross-set alignment index was averaged separately over the first three and last three sessions of training on each novel set.

We further used the population classifier to visualize neural population trajectories along the decision-formation axis for correct and error trials separately (Fig. 4E). For each face set, we first trained a category classifier on correct trials with a 100-ms sliding window, following the procedure described above. We then used the classifier weights (*w_i_* in Eq. 3) to project population activity onto the classifier axis for correct and error trials separately. Because the classifier was trained independently at each time point, the projection axis varied dynamically over time. This was suitable for capturing the rotational decision dynamics observed in the PC space (Fig. 2C).

#### Velocity vector field

We constructed velocity vector fields to visualize the average direction of neural state changes reflecting decision formation during trial execution (Fig. 4F; Chaudhuri et al. 2019; Wang et al. 2023). The aim of the analysis was not to identify underlying autonomous dynamics or flow field (Luo et al. 2025a) but to visualize the average velocity of single-trial population signals as a signature of underlying computations. We first identified a stable 1D axis that best captured the divergence of population signals toward the two choices by applying PCA to trial-averaged PSTHs for the two choices within 250–600 ms after stimulus onset, using correct trials only. Single-trial neural trajectories were then projected onto the first PC (PC1) axis after being smoothed with a Gaussian filter (standard deviation, 20 ms) and detrended for each unit and time point. Because the trajectories depend on stimulus strength, we subsampled trials with matched stimulus-strength distributions between the trained set (set 1) and the novel set, ensuring a fair comparison. We further restricted the analysis to easy trials (above 30% morph), which were equally present across all sessions throughout generalization training. Instantaneous velocity (*v*) along the PC1 axis at time point *t* for trial *i* was estimated as the change in projected neural activity (*p_i_*(*t*)):

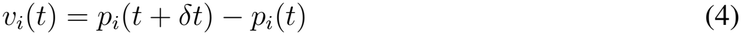

where *δt*, the time window for computing the derivative, was set to 20 ms.

To visualize the velocity field, all time points across trials were pooled and binned into 20 bins along the PC1 axis and 20 bins along the time axis spanning 0–600 ms after stimulus onset. Within each grid cell, the average velocity was computed across all samples falling into that cell. Thus, the resulting velocity field (*V* (*p^′^, t^′^*)) at binned position *p^′^* along the PC1 axis and binned time window *t^′^* was:

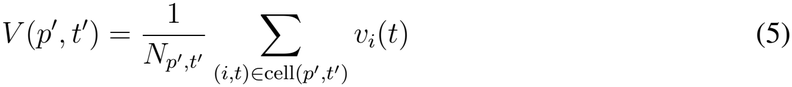

where *N_p′,t′_* is the number of samples in cell (*p^′^*, *t^′^*). The velocity along the time axis was constant across grid cells, reflecting the uniform progression of time. The velocity vector displayed in each cell was defined as the vector sum of these temporal and neural-state components. Grid cells containing fewer than 100 samples (trials and time points) were excluded from visualization.

To quantify the extent to which a velocity field showed a clear diverging pattern toward two choices, we defined a metric termed divergence (Supplementary Fig. 4E). Averaging the velocity field across the 200–400 ms post-stimulus period for each PC1 bin yielded a one-dimensional plot of velocity as a function of PC1 position (Fig. 4F, right). We found that this function becomes approximately sinusoidal when the velocity field shows a diverging pattern. We therefore fitted a sinusoidal function:

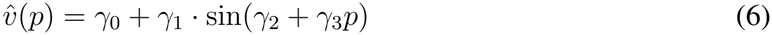

where *γ*_0_ through *γ*_3_ are fitted coefficients. Divergence (*D*) was defined based on the two extreme values of the fitted functions (*γ*_0_ + *γ*_1_ and *γ*_0_ *− γ*_1_) that had the largest difference in the velocity:

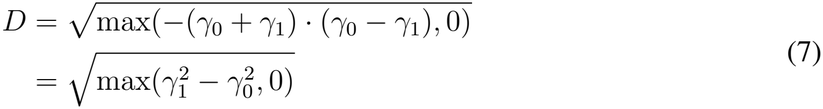

Divergence is large when the velocities at the two extrema are strong and in opposite directions, and small when they are weak or in similar directions (i.e., when *γ*_0_^2^ is large). Divergence was calculated separately for the trained (set 1) and novel stimulus sets in each session (Supplementary Fig. 4F, G). To compare divergence between sets, we computed a divergence ratio, defined as the divergence of the novel set divided by that of set 1 (Supplementary Fig. 4F, G). A greater divergence ratio indicates that the velocity field of the novel set showed a clearer diverging pattern compared to that of set 1.

#### Analysis of face identity representations

After completing generalization training, we performed an additional experiment in which 40 novel facial identities (20 humans and 20 monkeys) were presented to the monkeys (see above). To check if the diversity of facial identities yielded response variabilities outside decision-formation dynamics, we subtracted the mean PSTHs averaged across all face identities for each choice. We calculated the explained variance of the residual neural activities (Fig. 6B) and compared it against a null distribution obtained by shuffling condition and unit labels before PCA. The participation ratio (PR) further quantified the effective dimensionality of population variance as:

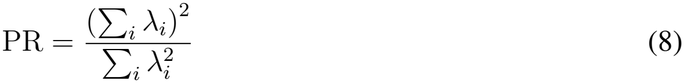

where *λ_i_* are the eigenvalues corresponding to the *i*-th PC.

To characterize the representational structure of facial identity during decision formation, we applied representational similarity analysis (Kriegeskorte et al. 2008) separately within each species category. For each identity, we computed the average firing rate of each unit over a fixed time window (Figure 6C used 200–400 ms from stimulus onset) and defined pairwise neural dissimilarity as 1 *−* Pearson’s correlation, yielding a 20 *×* 20 representational dissimilarity matrix (RDM). The resulting RDMs were visualized using classical multidimensional scaling. An identical procedure was applied to the output of the active appearance model (AAM) and to the activity of recurrent units in the 1D and multi-D RNN receiving AAM input. The similarity between two RDMs was quantified using Kendall’s tau (Fig. 6D). All analyses were restricted to correct trials and within each category, excluding any contribution of choice-selective responses.

To examine the temporal stability of facial identity representations (Fig. 6F), we computed Kendall’s tau between RDMs derived from a 100-ms sliding window across three task epochs aligned to stimulus onset, offset, and FP offset. To dissociate stability of the representational geometry from stability of single-unit firing patterns, we applied the same sliding window to a *N ×* 20 matrix of unit responses (responses of *N* units to 20 identities in each category) and computed Kendall’s tau across time on this matrix directly. If units encode facial identities with persistent responses, both the RDM and the response matrix would remain correlated across time. Under a dynamic coding regime, the RDM would be preserved across time while the underlying firing patterns would not.

We also examined the orthogonality of the decision-formation and identity-encoding axes (Fig. 6E). Population activity was projected onto the top 12 PCs, with the number of PCs chosen according to the PR analysis (Fig. 6E). At each time point, for the 20 faces within each category, we defined two axes from the projected population activity: the decision-formation axis (orange arrow, Fig. 6E inset) as the temporal derivative of the mean neural trajectory, and the identity-encoding axis (gray arrow, Fig. 6E inset) as the first eigenvector of the across-identity variance of the neural states. The angle between these axes was then computed from the absolute cosine similarity and averaged across the two categories. A null distribution was constructed from angles between a fixed unit vector and 10,000 uniformly distributed random unit vectors in the same PC space (“random” in Fig. 6E). Results did not qualitatively change depending on the choice of PC dimensionality. Figure 6E shows the result averaged within 250–350 ms from stimulus onset. When this analysis was repeated in a sliding window (Supplementary Fig. 6C), the decision–identity angle lay above the 5th percentile of this null range and leaned toward 90 ° during the key period of decision formation.

### Neural network models

We developed a family of neural network models comprising distinct visual processing and decision-making modules (Fig. 5A) to learn what model architectures could reproduce monkey generalization behavior and PFC response patterns. The visual processing module transformed raw face images into sensory representations approximating the face selectivity of inferotemporal (IT) neurons, while the decision-making module transformed these representations into binary choice outputs.

#### Visual processing module

We used two types of vision models previously shown to best account for face selectivity in IT cortex (Chang et al. 2021): the active appearance model (AAM) (Edwards et al. 1998) or CORnet-Z (Kubilius et al. 2018).

The AAM is a face-specific parametric model that captures both shape and appearance of faces (Chang and Tsao 2017). Shapes were defined by the positions of *∼*100 facial landmarks (e.g., outlines of facial features) and appearances were defined by pixel textures within triangles tessellated by the landmarks. The dimensions of both shape and appearance were reduced by PCA, yielding a *N/*2-dimensional representation each (total *N* dimensions). In our modeling, we set *N* = 20 and constructed AAM using both human and monkey faces, yielding a shared face space spanning both species. The number of dimensions did not strongly influence our results. To produce a distributed encoding of face-axis selectivity (Chang and Tsao 2017), the 20D parameter vectors were then multiplied by a *N × N* orthogonal Gaussian random matrix (Barak et al. 2013).

CORnet-Z is a deep neural network model optimized for predicting primate neural responses along the ventral-visual pathway, comprising V1-, V2-, V4-, and IT-like layers (Kubilius et al. 2018). We used the pretrained model and extracted activations of the IT-like layer (25,088 units) in response to our face stimuli. To be comparable with the AAM, dimensionality was reduced to the same value *N* using PCA. Following the same procedure as for the AAM, the *N*-D PC coefficients were multiplied by an orthogonal random matrix.

#### Decision-making module

We used vanilla recurrent neural networks (RNNs) as the decision-making module. To examine the effect of input dimensionality, we constructed two variants (Fig. 5B). In the “1D readout” model, a linear weighted sum of the *N*-D visual module outputs (*N* = 20 as described above) was computed to form a 1D momentary evidence, which was fed into the RNN. In the “multi-D input” model, the full *N*-D visual module outputs were passed directly into the RNN without any filtering.

Specifically, the 1D readout model filters the *N*-D sensory representation **u** with a readout weight vector **w**_ro_ *∈* R*^N^* , which is then distributed across RNN recurrent units (*n* = 100) using an input weight vector **w**_in_ *∈* R^100^. The RNN dynamics are governed by:

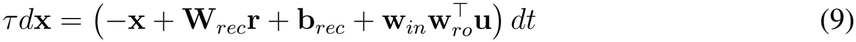

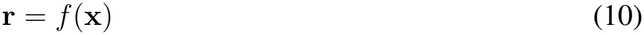

where **x** *∈* R^100^ is the state vector of recurrent units, **r** is the corresponding firing rate vector, **W**_rec_ *∈* R^100^*^×^*^100^ is the recurrent connectivity matrix with bias **b**_rec_, and *f* (*·*) is the ReLU activation function. Note that the input matrix **w**_in_**w**_ro_^⊤^ *∈* R^100^*^×N^* is rank 1, reflecting the 1D readout (Mastrogiuseppe and Ostojic 2018). The time constant *τ* was set to 100 ms. The simulation time step *dt* was set to 10 ms.

The RNN output was computed from the recurrent unit firing rates as:

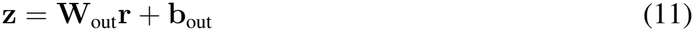

where **W**_out_ *∈* R^100^ is the output weight vector and **b***_out_* is the corresponding bias term. The model’s choice on each trial was determined by the output unit activity during the response period following the delay (see below for trial structure). Decision bounds were placed at *±*0.8, with the upper bound (+0.8) corresponding to a human face choice and the lower bound (*−*0.8) to a monkey face choice. The bound first reached by the output activity determined the model’s choice for that trial. If neither bound was reached, the choice was assigned according to the sign of the final output activity.

The multi-D model shares the same overall architecture as the 1D model, but it feeds the full *N* -D sensory representation (**u**) directly into the recurrent units. Accordingly, the rank-1 input matrix **w***_in_ ·* **w***_ro_* in the 1D model is replaced by an unconstrained input matrix **W***_in_ ∈* R^100^*^×N^* . The dynamics are governed by:

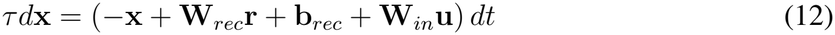

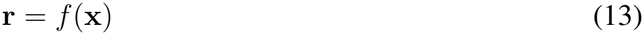

In Supplementary Figure 5B, we additionally evaluated the model using a tanh activation function instead of ReLU as *f* (*·*) and observed similar generalization performance.

To examine input dimensionalities in between the 1D and multi-D models, we additionally constructed a series of models in which the input connectivity matrix was constrained to be of rank *r* (*r* = 5, 10, 15; Fig. 5E). All other aspects of the architecture and training protocol were left unchanged. The 1D and multi-D models described above correspond to the extremes of this series.

#### Network training

The simulated trial structure for RNNs closely followed the actual experimental protocol. In each trial, a face stimulus was selected from a morph continuum with levels at *−*96%, *−*48%, *−*24%, *−*12%, *−*6%, 0%, 6%, 12%, 24%, 48%, and 96%. The stimulus was presented for a variable duration sampled from the same time range used in the monkey experiments (213–1,067 ms). Following stimulus offset, there was a delay period (500–1,000 ms) before the model output was evaluated to determine the choice.

The model training protocol also mirrored the design of the monkey experiments. Training began with face set 1 alone, using a curriculum learning approach in which stimulus difficulty was introduced incrementally. Initially, only the easiest stimulus strength (*±*96% morph level) was presented. Once the model met a predefined accuracy criterion, the next easiest stimulus strength was added. The accuracy criteria were set at 90%, 90%, 85%, 70%, and 55% correct for stimulus strengths of *±*96%, *±*48%, *±*24%, *±*12%, and *±*6% morph levels, respectively. This process continued until all morph levels were included in training. Following completion of curriculum learning, the model was trained for an additional 200 iterations on set 1 to consolidate performance. Each iteration consisted of a batch of 132 trials, followed by a single round of parameter updates. All parameters in the decision-making module (input, recurrent, and output weights) were trained at this phase, while the visual processing module was pretrained and remained fixed. During the generalization phase, the model was trained sequentially on novel sets together with all the previously trained sets: set 2 was trained alongside set 1 for 200 iterations, set 3 was trained alongside sets 1–2 for 200 iterations, and set 4 was trained alongside sets 1–3 for 200 iterations. During this phase, only the input and recurrent weights were updated.

Model parameters were optimized by minimizing the mean squared error between the network output and the target output, using the Adam optimizer with a learning rate of 0.001. This process was implemented using PsychRNN (Ehrlich et al. 2021) based on TensorFlow (version 2.11.0 with TensorFlow 1.x compatibility mode). To assess the consistency of results across random initializations, each model was trained 10 times with independently drawn initial parameters using the Glorot initialization, and all reported results reflect averages across these 10 repetitions.

#### Model evaluation and comparison

We evaluated model performance every 10 iterations during training and after completing training on each face set. In each evaluation, we generated a number of trials comparable to a monkey session. Specifically, we generated 5 *×* 132 trials, resulting in 660 trials per face set, covering all morph levels described above.

To enable direct comparison with experimental data, we applied the same behavioral and neural analyses to the model outputs as used for the actual recordings. We assessed models’ behavioral performance using psychophysical threshold. First, we quantified the thresholds across the sequential training protocol (Fig. 5C). Outliers exceeding 200% morph threshold were excluded from visualization. Second, to test generalization beyond the four face sets, we additionally evaluated the models on 20 novel random face sets (Fig. 5D). Behavioral thresholds for these sets were measured after training on each of sets 1–4.

For neural analyses, we first performed PCA on the activity of the 100 recurrent units to visualize population trajectories (Fig. 5F). Second, we applied dPCA to track the evolution of face set signals every 20 iterations during learning of set 2 (Fig. 5G). Because of differences in dynamics between artificial units and biological neurons, we evaluated the face set signal within *−*400–0 ms before delay off rather than during stimulus presentation. Third, we used within-set and cross-set classifiers to evaluate the decoding performance of the 100 recurrent units using the same time window as the actual data (Fig. 5H). Fourth, we projected error trials onto classifiers trained on correct trials to characterize the dynamics of error responses (Fig. 5I).

To examine how the rank of input connectivity matrix influences learning speed and generalization, we analyzed the accuracy of the input-rank model series during training (Fig. 5E). The accuracy learning curves for novel face sets (sets 2–4) were jointly fitted with an exponential model:

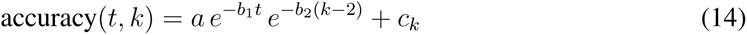

where *t* denotes iteration (0–190, step 10), *k* denotes set ID (2–4), *a* is the accuracy gap for set 2 at iteration 0 relative to its asymptote, *b*_1_ is the decay rate shared across the three sets, *b*_2_ is the generalization gain per trained set, and *c_k_* is the asymptotic accuracy of set *k*. We extracted two metrics from the fitted learning curves. Learning speed was defined as *b*_1_. Generalization performance was defined as 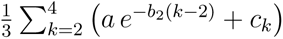, which is the average accuracy at the start of each novel set’s training block. Error bars denote 95% confidence intervals.

## Supplementary figures

**Figure S1:**
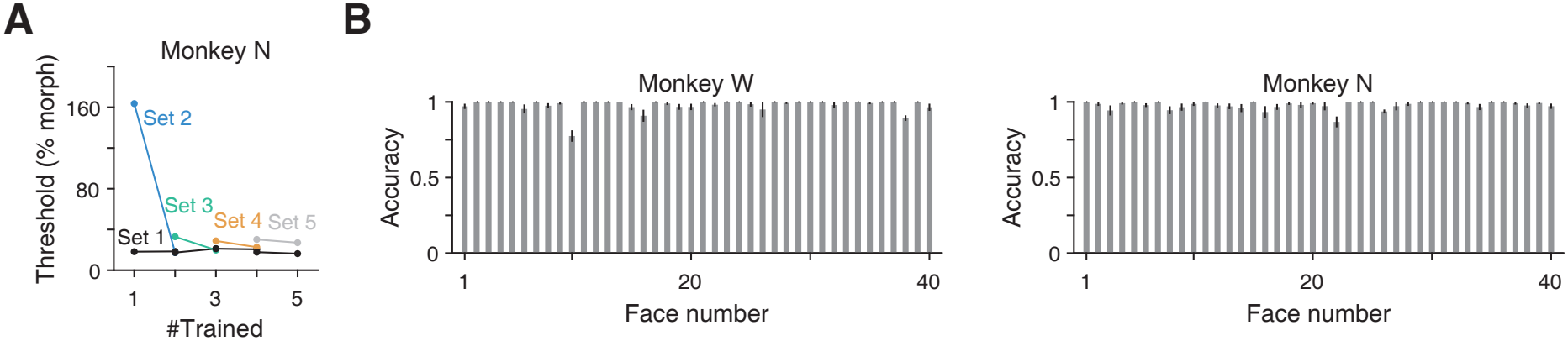
Monkeys generalized the categorization rule to many novel faces after training on multiple face sets. (**A**) In monkey N, we introduced a fifth morph set after training on the four sets. The monkey performed well from the first session, as it did for the fourth set. (**B**) In both monkeys, after training on four to five face sets, we presented 40 novel face images (20 human and 20 monkey faces; no morph intermediate). They performed near-perfectly on most images. Error bars are S.E.M. across trials.

**Figure S2:**
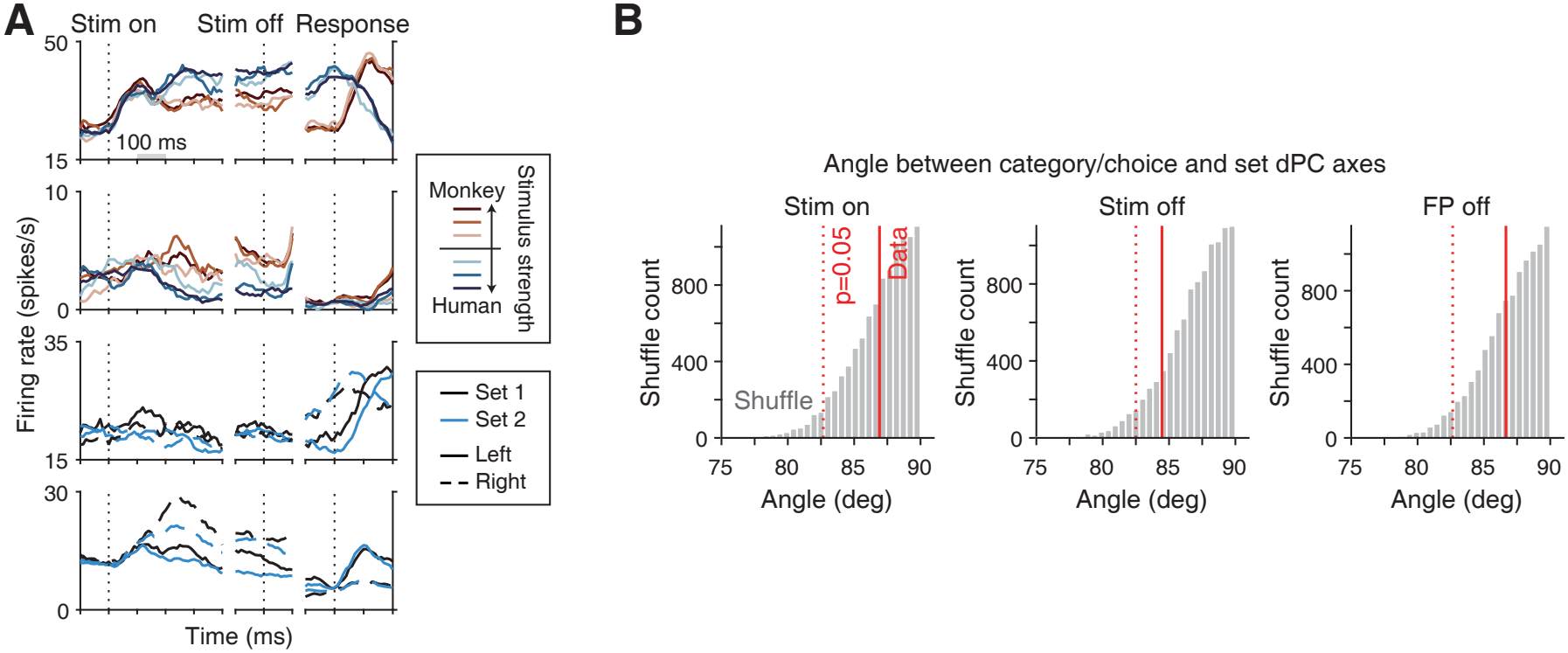
Dissociable encoding of face categories and face sets. (**A**) Other example units recorded from monkey N, showing selectivity for either face categories (human vs. monkey faces) or face sets. Data are from a session in which the monkey had fully learned set 2. (**B**) Angles between the neural axes encoding stimulus category/choice and face sets were indistinguishable from a null distribution. At each task epoch, we applied dPCA to neural responses factorized by choices and face sets, using only correct trials, and computed the cosine angle between the first dPCA axis of each factor (red line). The null distribution (“shuffle”) was obtained by independently permuting the two axes (10,000 permutations).

**Figure S3:**
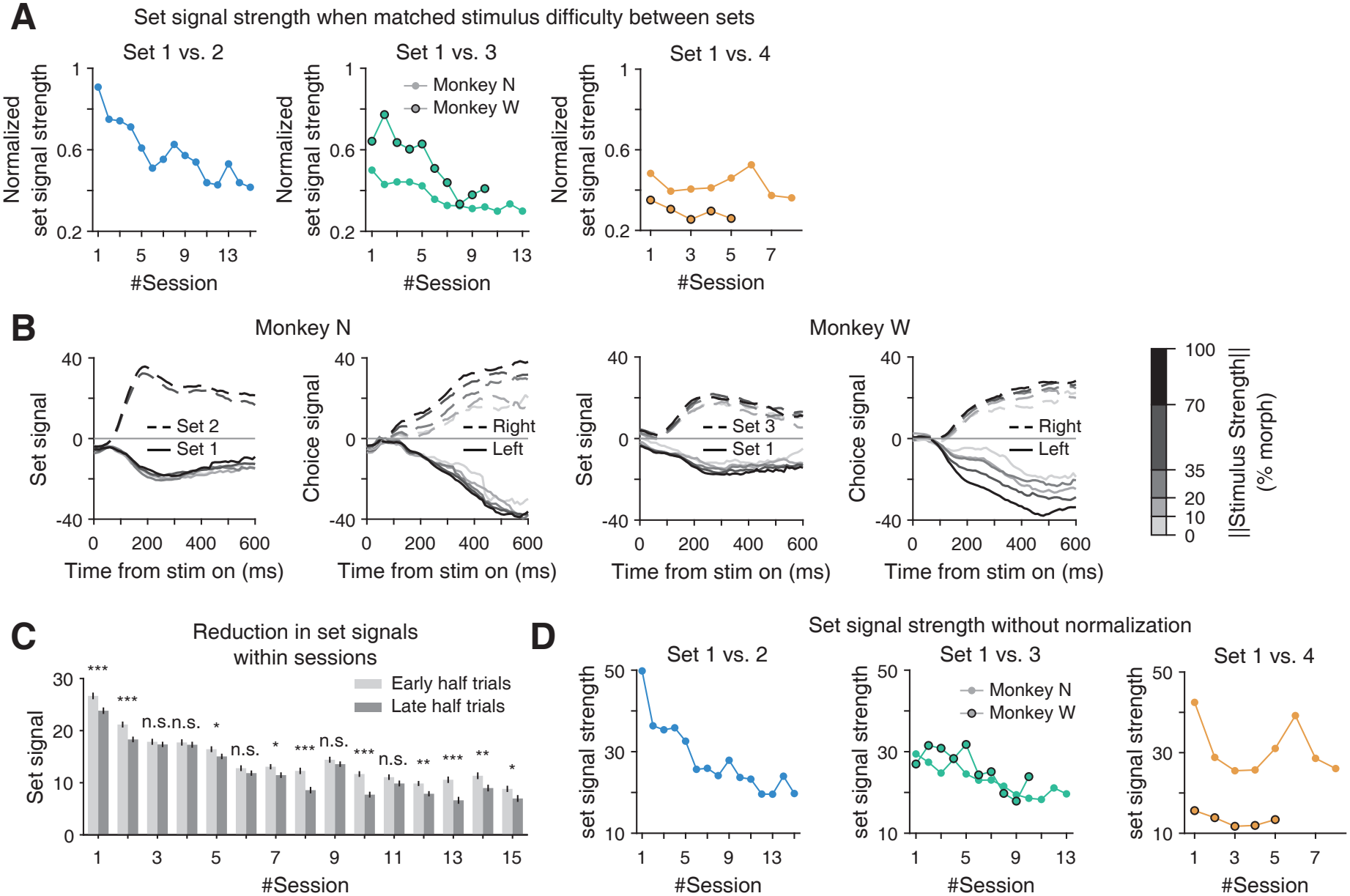
Additional analyses for the decrease in set signals during generalization learning. (**A**) The differential signals did not arise due to differences in task difficulty between the two sets. Because novel sets were more difficult in earlier sessions (i.e., lower choice accuracy), we sub-sampled trials from the train set at low stimulus strengths to approximately match correct rates between the two sets. Computing set signals using these sub-sampled trials yielded qualitatively similar results. Conventions are the same as in Fig. 3D. (**B**) Trials were grouped according to stimulus difficulty (absolute stimulus strength) and projected onto the set and choice dPCA axes. Along the set axis, trajectories did not separate by difficulty, supporting that the activity difference between two sets (set signal) did not arise due to their difference in task difficulty. In contrast, along the choice axis, trajectories separated by difficulty, with easier stimuli eliciting stronger choice signals, as expected from evidence accumulation models. (**C**) Within-session analysis. To characterize how set signals changed within individual sessions (Fig. 3G), we identified sessions in which set signal strength decreased from the first to the second half of trials. During set 2 training of monkey N, where a substantial reduction in set signals was observed across sessions (Fig. 3D top), 10 of 15 showed a significant within-session reduction in set signal (one-tailed t-test; n.s., not significant; * p < 0.05; ** p < 0.01; *** p < 0.001.). We selected these sessions and displayed their average in Fig. 3G. Error bars are S.E.M. across trials. (**D**) The decrease in set signals was evident even without normalizing set signals by choice signals. Normalization was applied in the main figure (Fig. 3D) to account for potential fluctuations in overall signal quality across sessions.

**Figure S4:**
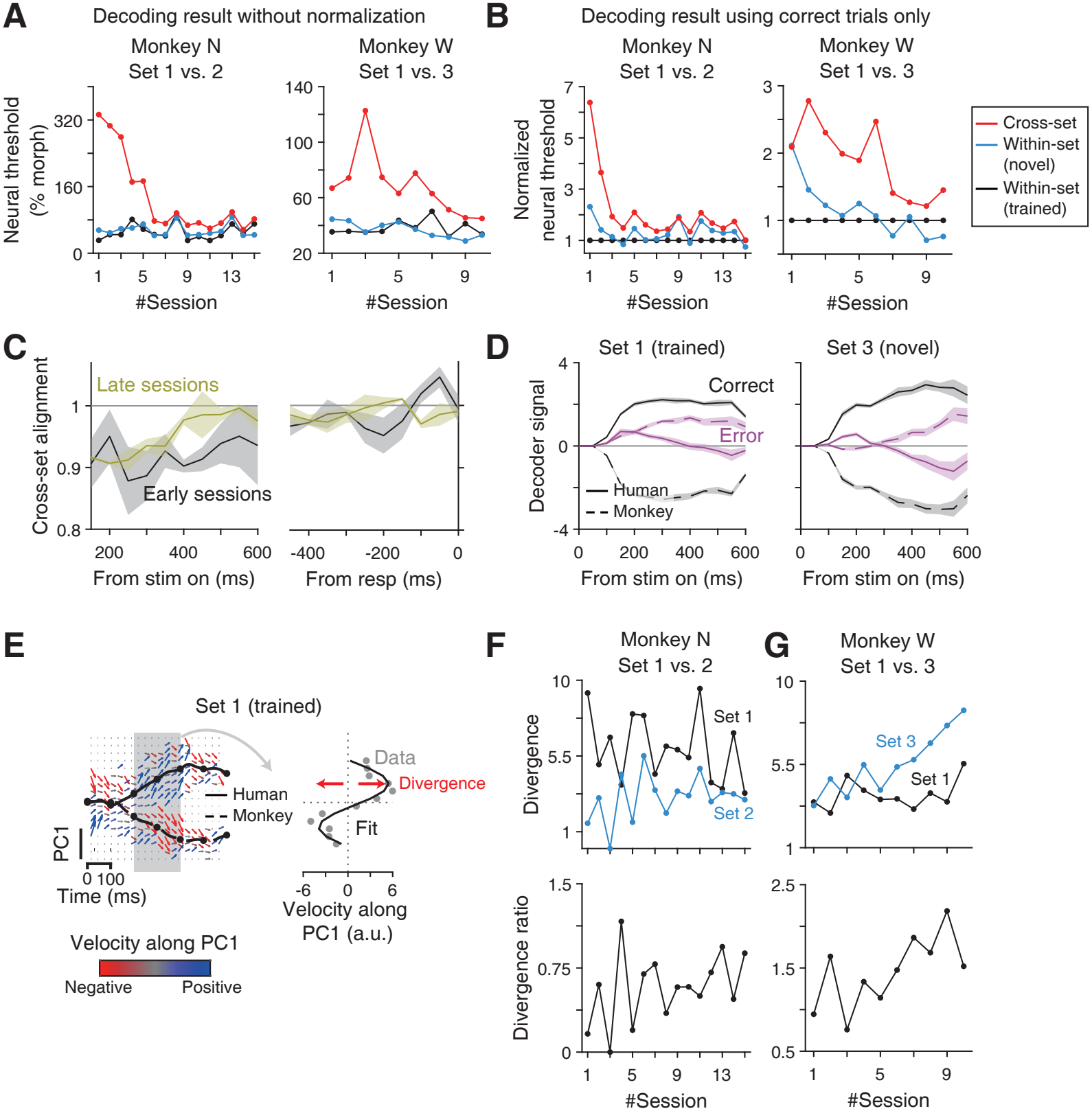
Additional analyses for geometry alignment and velocity fields. (**A**) Neurometric thresholds (Fig. 4C) without normalization. Qualitatively similar trends were observed, with additional session-by-session fluctuations. (**B**) Even when only correct trials were used, the decoding analysis yielded similar results as Figure 4C. (**C, D**) Monkey W results corresponding to Figure 4D and E. Error bars are S.E.M. across sessions. (**E**) To quantify the diverging pattern toward the two choices, we defined a divergence metric (D in Eq. 7) derived from the positive and negative peaks of a sinusoidal function fitted to velocity amplitudes along the PC axis. (**F, G**) Divergence across sessions for monkey N, set 2 (F), and monkey W, set 3 (G). Divergence for the well-trained set 1 remained relatively stable across learning, whereas divergence for the novel sets increased progressively (top). Accordingly, the divergence ratio (the novel set divergence normalized by that of set 1) increased with learning (bottom). In monkey W, novel set divergence (set 3) exceeded that of set 1 after learning, likely reflecting the monkey’s better behavioral performance for set 3 relative to set 1 after learning (see Fig. 1E bottom).

**Figure S5:**
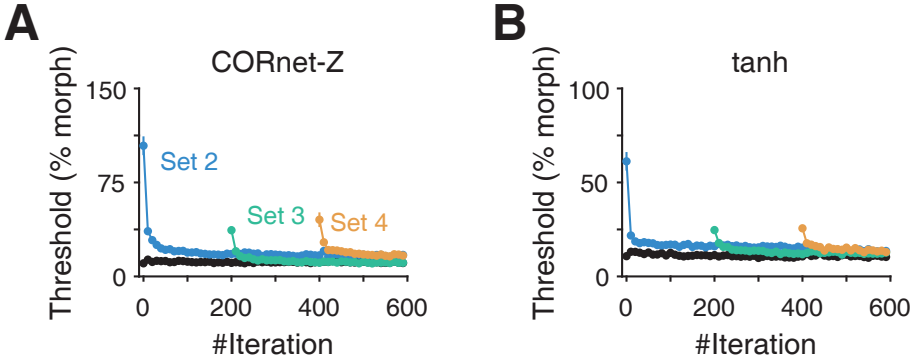
Additional analyses for neural network models. (**A**) Using CORnet-Z as the visual processing module, the model produced the patterns of behavioral generalization similar as the one with AAM. (**B**) Replacing the ReLU activation function with tanh did not qualitatively alter the generalization pattern. This panel used the AAM-RNN architecture. Error bars are S.E.M. across model instances.

**Figure S6:**
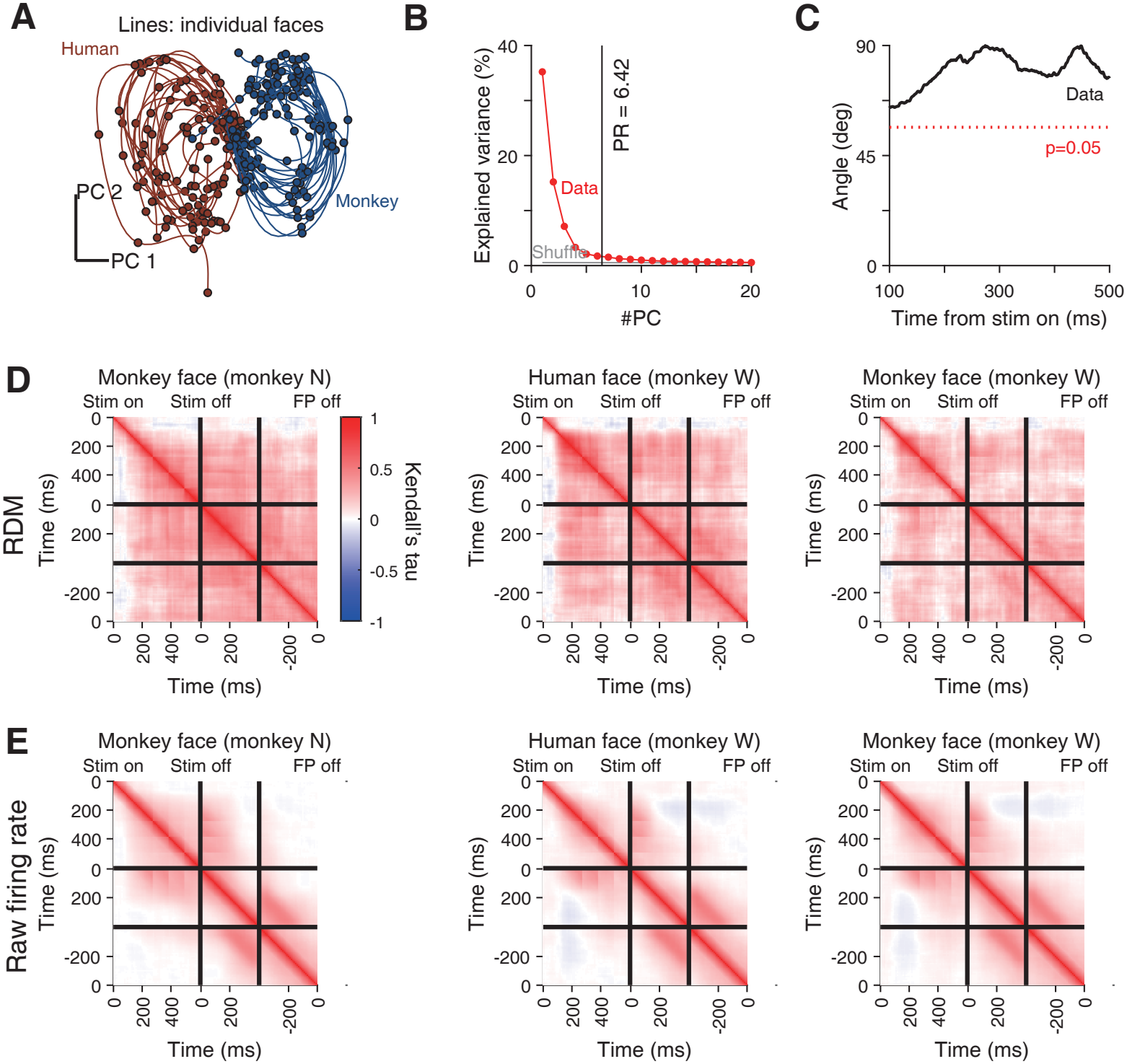
Additional analysis for the encoding of facial identities orthogonal to decision-making dynamics. (**A, B**) Monkey W results corresponding to Fig. 6A and B. (**C**) Angle between the decision-formation and identity-encoding axes (Fig. 6E) as a function of time. The null distribution (p = 0.05 indicates the 5th percentile) was estimated from angles between randomly sampled vector pairs in the same space as these two axes. The observed angle remained within the null range across time. Particularly, it was biased toward orthogonality (90°) during the key period of decision formation (250–350 ms after stimulus onset). (**D**) For both monkeys and both face categories, the representational similarity of face identities (RDM; see Fig. 6F) remained stable throughout the trial. (**E**) Raw firing-rate patterns across face identities changed dynamically in a trial.

